# Socioeconomic disadvantage moderates the association between air pollution and functional brain organisation in late childhood

**DOI:** 10.64898/2026.12.07.771875

**Authors:** Aurora Berto, Aaron Barron, Jetro J. Tuulari, Massimiliano Pastore, Ilkka Suuronen, Ashmeet Jolly, Ru Li, Mattia Veronese, Eleonora Maggioni, Paolo Brambilla, Saara Nolvi, Joana Cabral, Selen Atasoy, Morten L. Kringelbach, Isabella L.C. Mariani Wigley

## Abstract

**Background:** Ambient air pollution can disrupt brain maturation during development, with amplified neurobehavioral outcomes in socioeconomically disadvantaged areas. Whether socioeconomic disadvantage modifies associations between air pollution and functional brain organisation remains unclear. We investigated associations between prenatal and late-childhood air pollution exposure and functional brain organisation, the moderating role of socioeconomic disadvantage, and whether functional connectivity mediates associations with neurobehavioral outcomes.

**Methods:** Resting-state fMRI, neighbourhood disadvantage (ADI), mental health (CBCL), and cognition (NIH Toolbox) were assessed in 3,298 9-to-11 years-old children from the ABCD Study. Residential PM2.5, O3, and NO2 exposure was estimated for prenatal and late-childhood periods. Functional connectivity was characterized using Functional Connectome Harmonics (FCH) and Leading Eigenvector Dynamics Analysis (LEiDA). Bayesian multilevel models tested pollutant-brain associations, ADI moderation, and mediations with neurobehavioral outcomes.

**Findings:** Prenatal and late-childhood air pollution exposure was associated with altered functional connectivity within default-mode, visual, frontoparietal, and limbic-temporal networks for FCH power and energy, and LEiDA fractional occupancy, confined to children living in the most deprived neighbourhoods. Dwell-times associations with pollution were independent of ADI. Default-mode network dynamics showed small indirect effects linking exposure to neurobehavioral measures.

**Interpretation:** Associations between air pollution and children’s functional brain organisation varied with neighbourhood disadvantage, extending prior evidence beyond behavioural and cognitive outcomes. Addressing air quality and neighbourhood disadvantage jointly may promote a better understanding of the complex environmental milieus that steer brain development.

**Funding:** Sigrid Jusélius Foundation, Emil Aaltonen Foundation, Finnish Medical Foundation, State Grants for Clinical Research (VTR), and Signe and Ane Gyllenberg Foundation.

**Research in context:** *Evidence before this study:* We searched PubMed and Google Scholar from database inception to March 1, 2026, for English-language articles combining terms for air pollution (“air pollution”, “PM2.5”, “O3”, “NO2”, “particulate matter”, “ozone”) with terms for brain imaging and development (“resting-state fMRI”, “functional connectivity”, “brain network”, “neurodevelopment”) in paediatric populations (“children”, “adolescents”, “ABCD Study”). Retrieved records were screened for adjustment or effect modification by neighbourhood socioeconomic disadvantage. We identified 32 studies reporting associations between air pollution exposure, brain development, and cognitive and behavioural outcomes. Prenatal exposure, particularly to particulate matter, has been associated with adverse birth outcomes and cognitive and psychiatric impairment evident from infancy and extending into childhood, while childhood exposure has been linked to accelerated cortical thinning, reduced brain volume, and altered resting-state functional connectivity. Recent work has begun to apply multivariate, data-driven approaches, including connectome-based predictive modelling, to link early-life exposure to individual connectivity patterns, but has continued to rely on static, region-based representations of functional connectivity. Neighbourhood socioeconomic disadvantage has been independently associated with altered brain development and has been shown to exacerbate the adverse cognitive and behavioural effects of air pollution. Further, we ran additional targeted searches combining the air pollution terms with “connectome harmonics” and “leading eigenvector dynamics analysis”, but we identified no studies investigating the effects of prenatal and childhood air pollution exposure on functional brain organisation using Functional Connectome Harmonics (FCH) or Leading Eigenvector Dynamics Analysis (LEiDA), nor any evaluating neighbourhood socioeconomic disadvantage as a moderator of these associations.

*Added value of this study:* We address this gap by investigating, in 3,298 children from the Adolescent Brain Cognitive Development (ABCD) Study, whether prenatal and late-childhood air pollution exposure is associated with alterations in large-scale functional brain organisation, and whether neighbourhood socioeconomic disadvantage moderates this association. Using data from the ABCD study assessed when the participants were 9-11 years old, we applied two complementary approaches, FCH and LEiDA, to characterize the spatial and the temporal organisation of functional brain landscape. By integrating advanced connectome modelling with environmental exposure data and neighbourhood socioeconomic deprivation, our study provides novel population-level evidence that the association between air pollution and functional brain organisation depends on the socioeconomic context in which children live.

*Implications of all the available evidence:* Taken together, previous evidence and our findings suggest that air pollution exposure in socioeconomically deprived contexts may influence not only brain structure but also the maturation of large-scale functional brain dynamics. Exploratory analyses further suggest that altered functional brain organisation may represent one pathway linking pollution exposure to cognitive and behavioural outcomes, and intriguingly this link might be pollutant specific. Our findings add novel neurobiological evidence to the growing body of work showing that environmental and social disadvantage jointly undermine child health, reinforcing the case for integrated environmental and social policy to protect neurodevelopment during critical periods of brain maturation. Such action is consistent with, and lends new urgency to, global commitments to reduce inequalities and promote health and wellbeing for all children (Sustainable Development Goals 3 and 10).

## 1. Introduction

Air pollution is a leading environmental risk factor for global health. Ambient concentrations exceed WHO air quality guidelines for most of the world’s population, and air pollution contributes to an estimated several million deaths each year.^1^ Beyond these systemic effects, air pollution has been linked to poorer brain health across the lifespan, potentially through mechanisms including neuroinflammation, oxidative stress, and disruption of the blood-brain barrier.^2^

The brain is highly plastic during development, progressing through discrete stages, each representing a window of heightened vulnerability to environmental exposures. This vulnerability is greatest during the earliest and most rapid phases of brain growth, making children particularly susceptible to insults such as air pollution.^3^ In utero, particulate matter crosses the placental barrier and has been associated with adverse birth outcomes and cognitive and psychiatric impairment, detectable from infancy and extending into late childhood.^2^ By preadolescence, pollutant exposure has been associated with accelerated cortical thinning, reduced brain volume, and altered functional network organisation, including reduced default-mode network integration and delayed maturation.^4,5,6^ Within the exposome framework, which conceptualises environmental and social exposures as jointly shaping health across the lifespan, neighbourhood socioeconomic disadvantage represents a key structural exposure that may condition children’s vulnerability to pollutants.^7,8^

Neighbourhood socioeconomic disadvantage is independently associated with altered brain development, including reduced network efficiency, altered hub organisation, and deviations in the developmental trajectories of frontoparietal, default-mode, and cognitive control systems.^9^ Importantly, socioeconomic context and air pollution are closely intertwined, underscoring the complexity of the environments in which children develop.^3,7^ Neighbourhood disadvantage has also been associated with worse cognitive outcomes following pollution exposure, particularly among children raised in high-poverty neighbourhoods.^8^ However, whether this disadvantage moderates the impact of pollution on large-scale functional brain organisation remains untested.

Connectome-based approaches capture complementary aspects of large-scale brain organisation: Functional Connectome Harmonics^10^ (FCH) characterises its spatial architecture, while Leading Eigenvector Dynamics Analysis^11^ (LEiDA) characterises its temporal dynamics, both with high sensitivity to cognitive and clinical phenomena. We have previously applied both frameworks in neonates and preadolescents, demonstrating their ability to capture biologically meaningful features of early brain organisation.^12,13^

We hypothesised that neighbourhood socioeconomic disadvantage moderates the impact of air pollution on functional brain organisation. Here, in 3,298 children aged 9-11 years from the Adolescent Brain Cognitive Development (ABCD) Study^14,15^, we characterised prenatal and late-childhood air pollution exposure in relation to functional brain organisation, using FCH and LEiDA, and tested this hypothesis. We further examined whether altered brain organisation mediates associations between prenatal and late-childhood pollution exposure and neurocognitive and mental health outcomes, with analyses involving late-childhood exposure treated as exploratory given the concurrent timing of exposure and mediator assessment (Figure 1).

**Figure 1.**
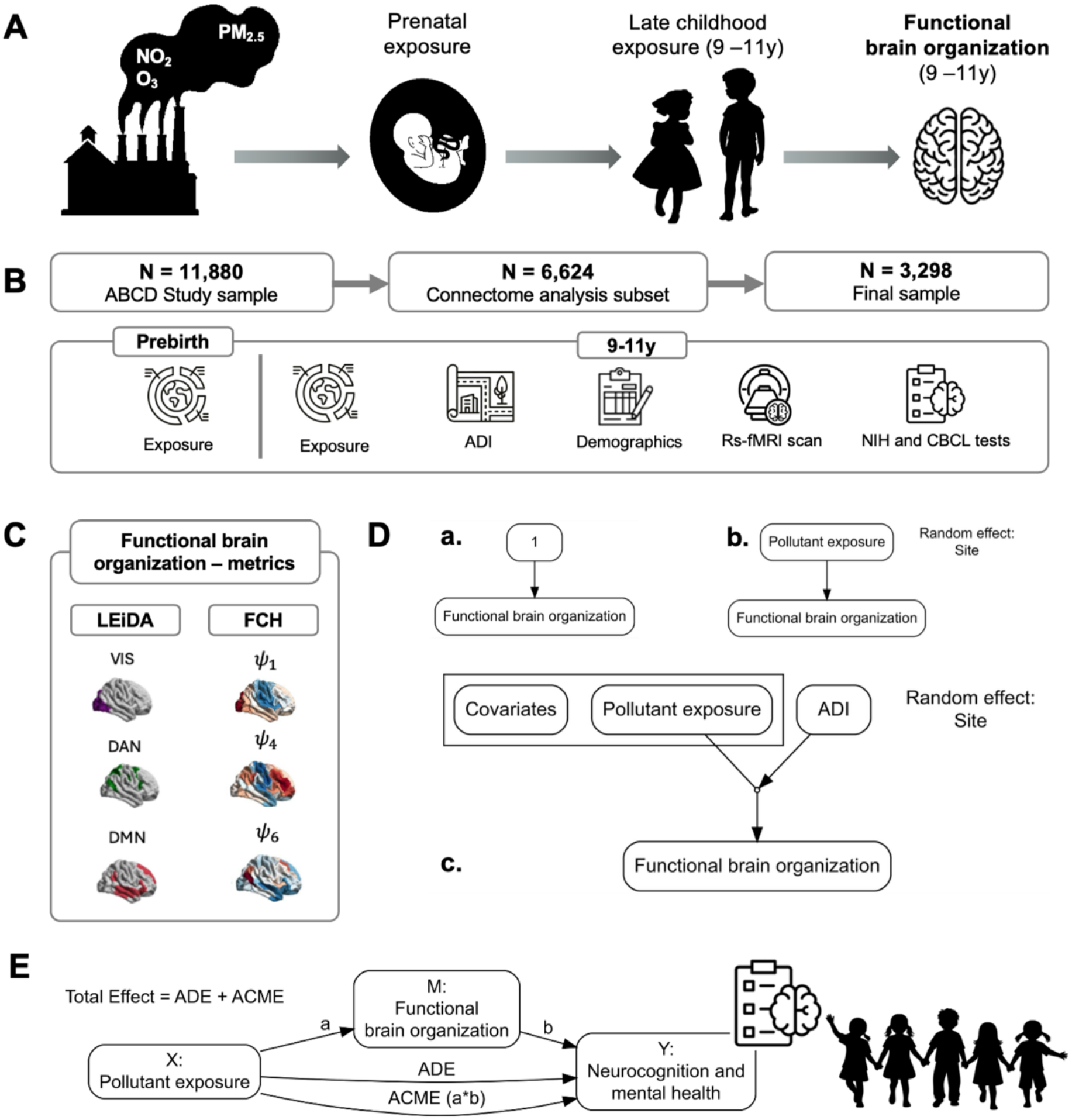
Overview of the study design, analytical framework, and functional brain organisation analyses. **A.** Schematic overview of the study design. Exposure to ambient air pollution (PM2.5, NO2 and O3) was assessed during prenatal and late-childhood (9-11 years) periods and related to functional brain organisation at age 9-11 years. **B.** Flow chart of participant selection from the ABCD Study. Of 11,880 participants at baseline, 6,624 were included in the functional connectome analyses, of which 3,298 were retained in the final analytical sample. Data included environmental pollution exposures (prenatal and late-childhood), ADI as neighbourhood deprivation index, demographic variables (sex, age, pubertal development, ethnicity, birth weight), resting-state fMRI mean time series, and NIH Toolbox and CBCL tests scores for neurocognitive abilities and mental health respectively. **C**. Brain feature extraction. Spatial patterns of functional connectivity were derived using FCH, whereas its temporal dynamics were characterized using LEiDA. Power and energy (from FCH), and fractional occupancies and dwell-times (from LEiDA) were derived as metrics of static and dynamic functional brain organisation, respectively. **D.** Linear model fitting and model comparison. Associations between pollutant exposure and brain metrics were estimated using Bayesian multilevel regression models. Model comparison via LOO-CV was used to assess the best model between (a) a null one, (b) a pollutant-only one, and (c) a full model adjusted for covariates and including the pollutant × ADI interaction. Models b and c were run considering the site as a random effect. **E.** Mediation analysis. Mediation models were used to address the brain dynamics contribution in the relationship between prenatal and late-childhood pollution exposure and neurocognitive abilities and mental health at 9-11 years. All models were run considering the acquisition site as random effect. All regression coefficients were then standardized for better comparability and correction for multiple comparisons was also applied. PM2.5, particulate matter with aerodynamic diameter ≤ 2.5 µm; O3, ozone; NO2, nitrogen dioxide; ABCD, Adolescent Brain Cognitive Development; CBCL, Child Behaviour Checklist; FCH, Functional Connectome Harmonics; LEiDA, Leading Eigenvector Dynamics Analysis; VIS, visual network; DMN, default-mode network; DAN, dorsal-attention network; LOO-CV, leave-one-out cross-validation; ADI, Area Deprivation Index; ADE, average direct effect; ACME average causal mediation effect.

## 2. Methods

### 2.1 Participants

Data used in this study were obtained from the baseline assessment of the ABCD Study (Data Release 5.0; https://abcdstudy.org/scientists/data-sharing/), the largest ongoing longitudinal study of child and adolescent development in the US, comprising 11,880 children aged 9-11 years recruited across 21 research sites. Parental written informed consent and child assent were obtained in accordance with local institutional review board approvals. Participants underwent MRI assessment, and demographic, developmental, environmental, and neurobehavioral data were collected. Further details on recruitment and data acquisition are available in the ABCD Study protocols and associated publications (https://abcdstudy.org/scientists/protocols/)^14,15^.

Standard exclusion criteria, including medication use, relevant medical conditions, exclusion of one participant from each twin pair, and low birth weight (< 2,500g), were applied to the 6,624 participants with successfully processed connectome data, resulting in a final analytical sample of 3,298 children (Table 1). Sex, age at scan, ethnicity, pubertal development score, and birth weight were included as covariates.

**Table 1.** Descriptive characteristics of the study sample. The final analytical sample consists of 3,298 participants selected from the subset of subjects with successfully processed connectome data (N = 6,624), after applying standard exclusion criteria. The table summarizes prenatal and late-childhood exposure levels to air pollutants (PM2.5, O3, and NO2), demographic and developmental covariates, neurocognitive (NIH Toolbox) age-corrected scores, and mental health (CBCL) t-scores. Age at scan was used in months to account for more subtle differences between subjects (all aged 9-11 years). Pubertal Development Scale (PDS) is a discrete variable obtained by averaging youth- and parent-reported measures (scores from 1 to 5), accounting for sex differences. Continuous variables are reported as mean ± SD, [Min. Max]; categorical ones are reported as counts per class, with percentages in brackets. PM2.5, particulate matter with aerodynamic diameter ≤ 2.5 µm; O3, ozone; NO2, nitrogen dioxide; ADI, Area Deprivation Index; a.u., arbitrary units.

| **Domain** | **Variable (Level)** |  | **Mean (SD or N %)** | **[Min, Max]** |
|---|---|---|---|---|
| Demographic and developmental covariates | Age at scan (months) |  | 118.64 (7.51) | [107, 132] |
|  | Birth weight (kg) |  | 3.27 (0.44) | [2.72, 4.99] |
|  | Pubertal development (a.u.) |  | 1.80 (0.71) | [1.00, 5.00] |
|  | Sex | Male (M) | 1841 (55.8 %) |  |
|  |  | Female (F) | 1457 (44.2 %) |  |
|  | Ethnicity | White (W) | 2113 (64.1 %) |  |
|  |  | Black (B) | 272 (8.2 %) |  |
|  |  | Hispanic (H) | 558 (16.9%) |  |
|  |  | Asian (A) | 51 (1.5%) |  |
|  |  | Other (O) | 304 (9.2 %) |  |
| Socioeconomic context | ADI percentage |  | 36.45 (25.01) | [1.00, 100] |
|  | ADI quintiles | Q1 (0-16 %) | 759 (23.0 %) |  |
|  |  | Q2 (17-27 %) | 688 (20.9 %) |  |
|  |  | Q3 (28-49 %) | 662 (20.1 %) |  |
|  |  | Q4 (50-63 %) | 670 (20.3 %) |  |
|  |  | Q5 (64-100 %) | 519 (15.7 %) |  |
| Ambient air pollution | Prenatal PM<sub>2.5</sub> (µg/m<sup>3</sup>) |  | 10.83 (2.43) | [3.34, 20.53] |
|  | Prenatal O<sub>3</sub> (µg/m<sup>3</sup>) |  | 40.33 (4.92) | [29.00, 59.67] |
|  | Prenatal NO<sub>2</sub> (µg/m<sup>3</sup>) |  | 26.83 (9.79) | [2.04, 56.10] |
|  | Late-childhood PM<sub>2.5</sub> (µg/m<sup>3</sup>) |  | 7.59 (1.51) | [1.72, 15.90] |
|  | Late childhood O<sub>3</sub> (µg/m<sup>3</sup>) |  | 41.76 (4.53) | [29.85, 55.95] |
|  | Late-childhood NO<sub>2</sub> (µg/m<sup>3</sup>) |  | 19.09 (5.74) | [1.99, 35.31] |
| Neurocognitive and mental health scores | NIH Toolbox – Fluid components |  | 98.21 (16.67) | [45, 190] |
|  | NIH Toolbox – Crystalized components |  | 109.08 (17.79) | [60, 195] |
|  | NIH Toolbox – Total components |  | 104.10 (17.09) | [50, 180] |
|  | CBCL – Internalizing factors |  | 48.45 (10.38) | [33, 93] |
|  | CBCL – Externalizing factors |  | 44.99 (9.80) | [33, 83] |

### 2.2 MRI processing and connectome analysis

MRI acquisition followed the standardized ABCD Study protocol across 21 sites.^14^ Structural and functional MRI (fMRI) data were pre-processed using fMRIPrep v23.1.3 and XCP-D v0.7.0, including anatomical normalization, motion and distortion correction, functional-structural co-registration, confound regression, and band-pass filtering.^16,17,18^ Participants with average framewise displacement (FD) ≥ 0.4 mm or incomplete imaging data were excluded. Resting-state mean fMRI time series were extracted from the final sample of 6,624 subjects, using a 114-region parcellation comprising 100 cortical regions from the Schaefer-100 atlas^19^ and 14 subcortical regions derived from established subcortical atlases.^20,21,22^ Further details are provided in our previous publication.^13^

FCH were derived from the group-level static functional connectivity matrix via eigen-decomposition of the graph Laplacian, yielding harmonics ordered by spatial frequency (SI Figure S1).^10^ Harmonic power and energy were estimated for each component after excluding the null eigenvalue (SI Section 1.1.1).

LEiDA captures recurrent patterns of BOLD phase synchronisation. Instantaneous phase-locking patterns, estimated as the leading eigenvectors of Hilbert-transformed phase coherence matrices, were grouped via k-means clustering (K = 2-20) into recurrent brain states, each characterised by fractional occupancy (FO; probability of occurrence) and dwell-time (DT; mean duration) (SI Section 1.1.2, Figure S2).^11^ Cluster centroids were assigned to canonical resting-state networks by Yeo et al., (2011) based on Pearson correlations between positive centroid values and binary resting-state network masks.^23^ The optimal number of states (K) was determined using a data-driven procedure balancing network coverage and interpretability (SI Section 1.1.3).

### 2.3 Air pollution exposure assessment

Residential exposure to PM2.5, NO2, and O3 was estimated using model-based predictions integrating satellite data, land-use regression, and chemical transport models. Prenatal exposure was retrospectively estimated from residential history, linking birth-year addresses to daily pollutant estimates averaged across the prenatal period and weighted by time at each address. Late-childhood exposure was based on pollutant estimates for the year of the baseline MRI assessment.^24^

### 2.4 Neighbourhood socioeconomic disadvantage

Neighbourhood socioeconomic disadvantage was measured using the Area Deprivation Index (ADI), a census-tract-level composite of income, education, employment, and housing quality, converted into quintiles for analysis, with higher values indicating greater deprivation.^24,25^

### 2.5 Neurocognitive and mental health scores

Neurocognitive performance was assessed using the NIH Toolbox Cognition Battery, from which age-corrected Total, Crystallized, and Fluid Cognition Composite scores were included in the analyses.^26^ Mental health outcomes were assessed using the parent-reported Child Behaviour Checklist (CBCL) Internalizing and Externalizing T-scores, which respectively capture anxious, depressive, and somatic symptoms, and rule-breaking and aggressive behaviours.^27^

### 2.6 Statistical analyses

Associations between air pollution exposure, connectome-derived measures (FCH power and energy; LEiDA fractional occupancy and dwell-time), and the modulatory role of neighbourhood deprivation were examined using Bayesian multivariate regression models implemented using the *brms* package in R (version 4.5.0). Fractional occupancy, being compositional in nature, was modelled using a Dirichlet likelihood, while all other outcomes were modelled using Gaussian regression. For each derived brain metric, pollutant, and exposure window, the corresponding set of states/harmonics was modelled jointly as a multivariate outcome; and three multivariate models were compared: a null model including only the intercept; a pollutant-only model including prenatal or late-childhood exposure to PM2.5, O3, or NO2 as the sole predictor; and a fully-adjusted model including all covariates, together with the interaction between the pollutant and ADI. The latter two models included the site as a random effect. Within each set, models were compared via leave-one-out cross-validation (LOO-CV), and the model with the highest Bayesian stacking weight was retained for inference.

In a second step, Bayesian multivariate mediation models tested whether brain metrics mediated the association between pollutant exposure and neurobehavioral outcomes. A separate Gaussian model was fitted for each combination of mediator (one harmonic/state), pollutant, exposure window, and outcome. Exposure-mediator, mediator-outcome, and direct exposure-outcome paths were estimated jointly within one Bayesian framework, adjusting for covariates and ADI.

Model coefficients were standardized according to model type and outcome family (see SI Section 1.2 for details). Posterior distributions were corrected for multiple comparisons using the *multibayes* R package, applied separately within each set of models corresponding to the same metric.^28^ Effects were considered reliable when the 95% credible interval (CI) excluded zero and the corrected posterior probability (pd) exceeded 0.975; for mediation models, this criterion was applied exclusively to the indirect effect. Full model specifications and computational details are reported in SI Section 1.2. The main text reports only results surviving multiple-comparison correction; effects with an uncorrected pd > 0.975 are reported separately in SI Section 2.2.

## 3. Results

Overall, participants’ mean exposure to PM2.5 and NO2 exceeded the 2021 WHO air quality guidelines (5 and 10 µg/m³, respectively) but remained below WHO interim target 3 for PM2.5 and interim target 2 for NO2. Pollutant concentrations differ across ADI quintiles with differences small in magnitude and without following a consistent direction pattern. ADI percentile was weakly correlated with prenatal NO2, and all late-childhood pollutants concentrations (Table 1; SI Table S1, Figures S3-S4).

FCH identified six low-frequency gradients capturing the principal modes of large-scale functional organisation in the preadolescent brain, functionally characterized in comparison with adult reference gradients, encompassing visual-sensorimotor (ψ1), sensorimotor-multimodal (ψ2), parieto-temporal (ψ3), default-mode-frontoparietal (ψ4), dorsal-attention-frontoparietal (ψ5), and limbic-temporal (ψ6) patterns of functional connectivity (SI, Figure S5).^13^

From LEiDA, thirteen recurrent phase-locking states were identified as the optimal representation of large-scale resting-state dynamics (SI Section 1.1.3). These states showed consistent correspondence with canonical resting-state networks, representing the visual (with the highest occurrence), default-mode, dorsal-attention, ventral-attention, and frontoparietal networks, with correlation coefficients ranging from *r* = 0.48 to 0.85 (SI, Figure S5). Methodological details and validation analyses for FCH and LEiDA applied to the ABCD dataset have been reported previously.^13^

Across pollutants and exposure windows, LOO-CV stacking identified the fully adjusted model as best-performing for FCH power and energy and LEiDA fractional occupancy, while the pollutant-only model performed best for LEiDA dwell-times. This suggests that neighbourhood disadvantage moderates the associations between pollutant exposure and the spatial organisation and occurrence of functional brain networks, but not their persistence. Stacking weights are reported in SI Table S2; fully adjusted models surviving multiple comparison correction are presented below, with uncorrected estimates in SI Section 2.2.

In fully adjusted models, ADI’s modulatory role was assessed using posterior standardized β estimates and 95% CIs, reflecting differences in pollutant-exposure slopes across ADI levels relative to the first quintile (Q1; lowest deprivation); and each interaction effect can be interpreted as the change in the outcome, in standard-deviation units, associated with the exposure. Significant interactions were mainly observed in third and fourth quintiles, indicating that pollutant-brain associations diverged from those observed in last deprived neighbourhoods.

For FCH metrics, children living in the most deprived areas showed increased power and energy with higher pollution exposure across the visual-sensorimotor (ψ1), default-mode-frontoparietal (ψ4), and limbic-temporal (ψ6) patterns. Late-childhood PM2.5 exposure was associated with increased ψ4 power (β = 0.11, 95% CI [0.04, 0.18]) and energy (β = 0.10, [0.03, 0.17]); prenatal O3 exposure with increased ψ6 power (β = 0.03, [0.01, 0.04]); late-childhood O3 exposure with increased ψ1 energy (β = 0.03, [0.00, 0.05]); and prenatal NO2 exposure with increased ψ1 power (β = 0.01, [0.00, 0.03]) and energy (β = 0.02, [0.00, 0.03]). The consistency of effects across power and energy further supports the robustness of these associations (Figure 2; complete estimates in SI Tables S3-S4, Figures S6-S7).

**Figure 2.**
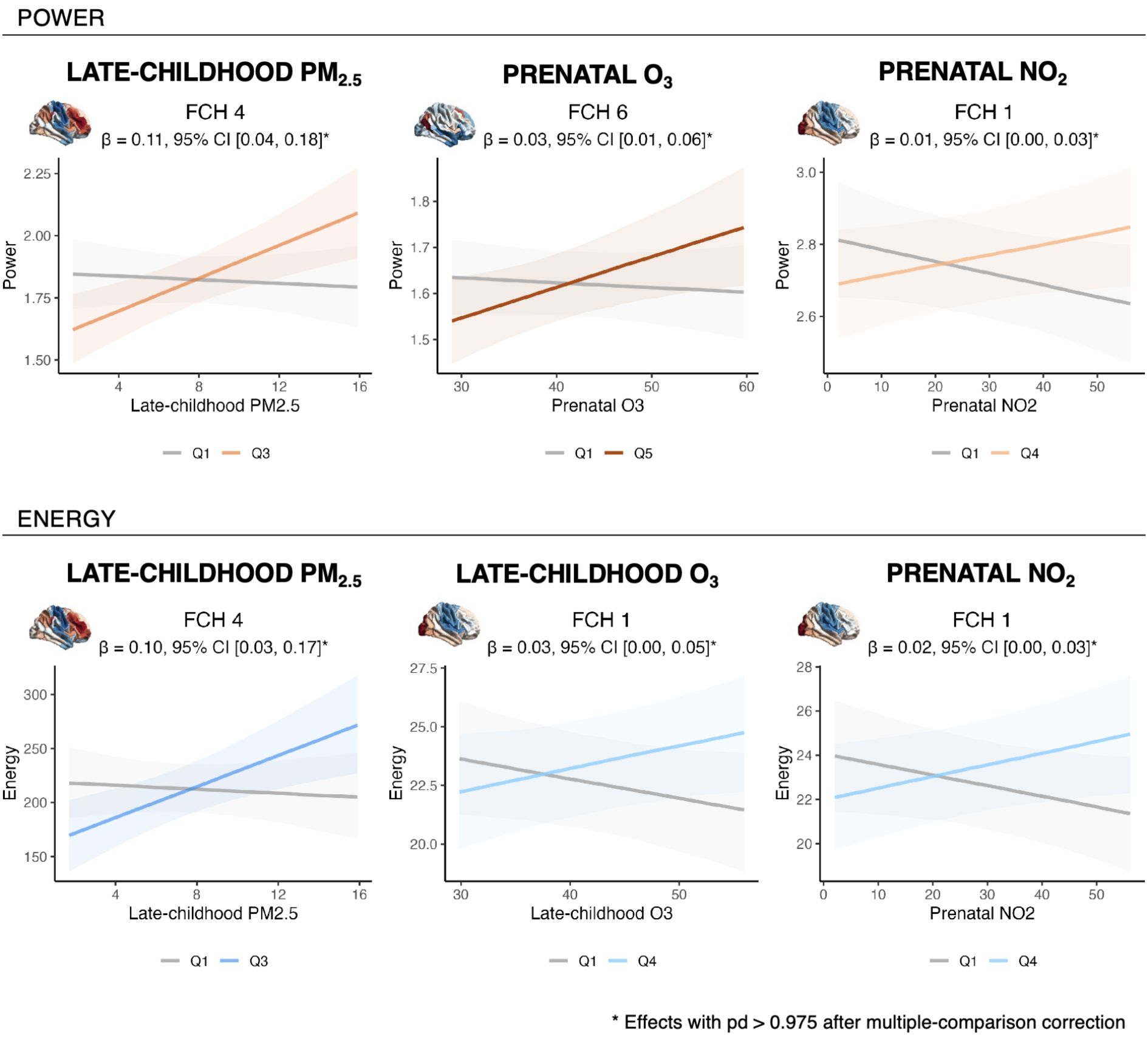
Conditional effects of prenatal and late-childhood air pollution exposure on FCHs power and energy, moderated by ADI (pd > 0.975 after correction). ADI was categorized into quintiles based on the distribution of the continuous variable. Linear regression lines are color-coded according to the functional connectome harmonic associated with each effect: ψ1, visual-sensorimotor harmonic; ψ2, sensorimotor-multimodal harmonic; ψ3, parieto-temporal harmonic; ψ4, default-mode-frontoparietal harmonic; ψ5, dorsal-attention-frontoparietal harmonic; ψ6, limbic-temporal harmonic. Within each plot, the grey line represents the lowest ADI level (Q1), which served as the reference category against which all other quintiles were compared. Associations were considered reliable when the 95% CI did not include zero, and posterior probability exceeded 0.975 after correction for multiple comparisons. ADI, Area Deprivation Index; CI, credible intervals; PM2.5, particulate matter with aerodynamic diameter ≤2.5 μm; O3, ozone; NO2, nitrogen dioxide.

For fractional occupancy, deprivation-dependent pollution effects mainly involve visual and default-mode networks, with broader effects on dorsal-attention and frontoparietal patterns. Prenatal PM2.5 exposure was associated with decreased visual network occupancy (β = - 0.13, [-0.24, -0.03]), whereas late-childhood exposure was associated with increased occupancy of the default-mode (β = 0.12, [0.02, 0.21]), visual (β = 0.15, [0.05, 0.25]), dorsal-attention (β = 0.13, [0.03, 0.23]), and frontoparietal (β = 0.21, [0.10, 0.31]) networks. O3 exposure was associated with decreased default-mode occupancy during both prenatal (β = - 0.16, [-0.27, -0.05]) and late-childhood (β = -0.14, [-0.25, -0.03]) periods, while prenatal NO2 exposure was associated with increased visual network occupancy (β = 0.17, [0.06, 0.27]). Overall, PM2.5 showed broader effects across networks and exposure windows, whereas O3 and NO2 effects were limited to default-mode and visual networks, respectively (Figure 3; complete estimates in SI Table S5, Figure S8).

**Figure 3.**
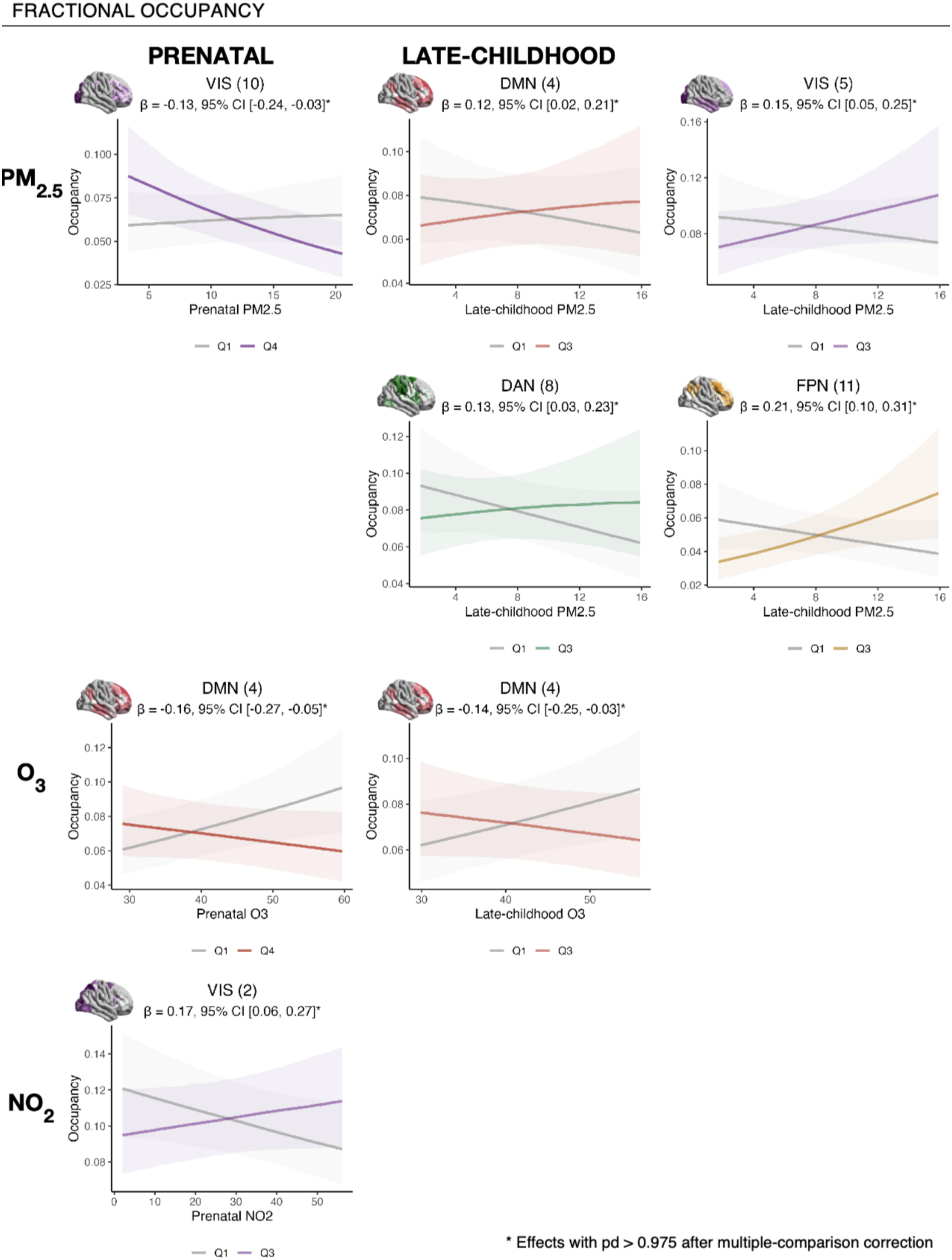
Conditional effects of prenatal and late-childhood air pollution exposure on phase-locking states fractional occupancy, moderated by ADI (pd > 0.975 after correction). ADI was categorized into quintiles based on the distribution of the continuous variable. Linear regression lines are color-coded according to the resting-state network associated with each effect: red for default-mode network (DMN), violet for visual network (VIS), green for dorsal-attention network (DAN), and yellow for frontoparietal network (FPN). Within each associated state, the grey line represents the lowest ADI level (Q1), which served as the reference category against which all other quintiles were compared. Associations were considered reliable when the 95% CI did not include zero, and posterior probability exceeded 0.975 after correction for multiple comparisons. ADI, Area Deprivation Index; CI, credible intervals; PM2.5, particulate matter with aerodynamic diameter ≤2.5 μm; O3, ozone; NO2, nitrogen dioxide.

For dwell-times, pollutant-only models revealed widespread associations between higher pollutant exposure and altered persistence across default-mode, visual, and dorsal-attention states, with consistent patterns across pollutants and exposure windows (SI Table S6, Figure S9).

Mediation effects were considered significant when the 95% CI of the standardized average causal mediation effect (ACME) excluded zero and the corrected posterior probability exceeded 0.975 (Figure 4; associations with uncorrected pd > 0.975 are reported in the SI, Figures S10-S12). Mediation analyses involving late-childhood exposure should be interpreted cautiously, as exposure, mediator and outcome were assessed concurrently and are therefore considered exploratory.

**Figure 4.**
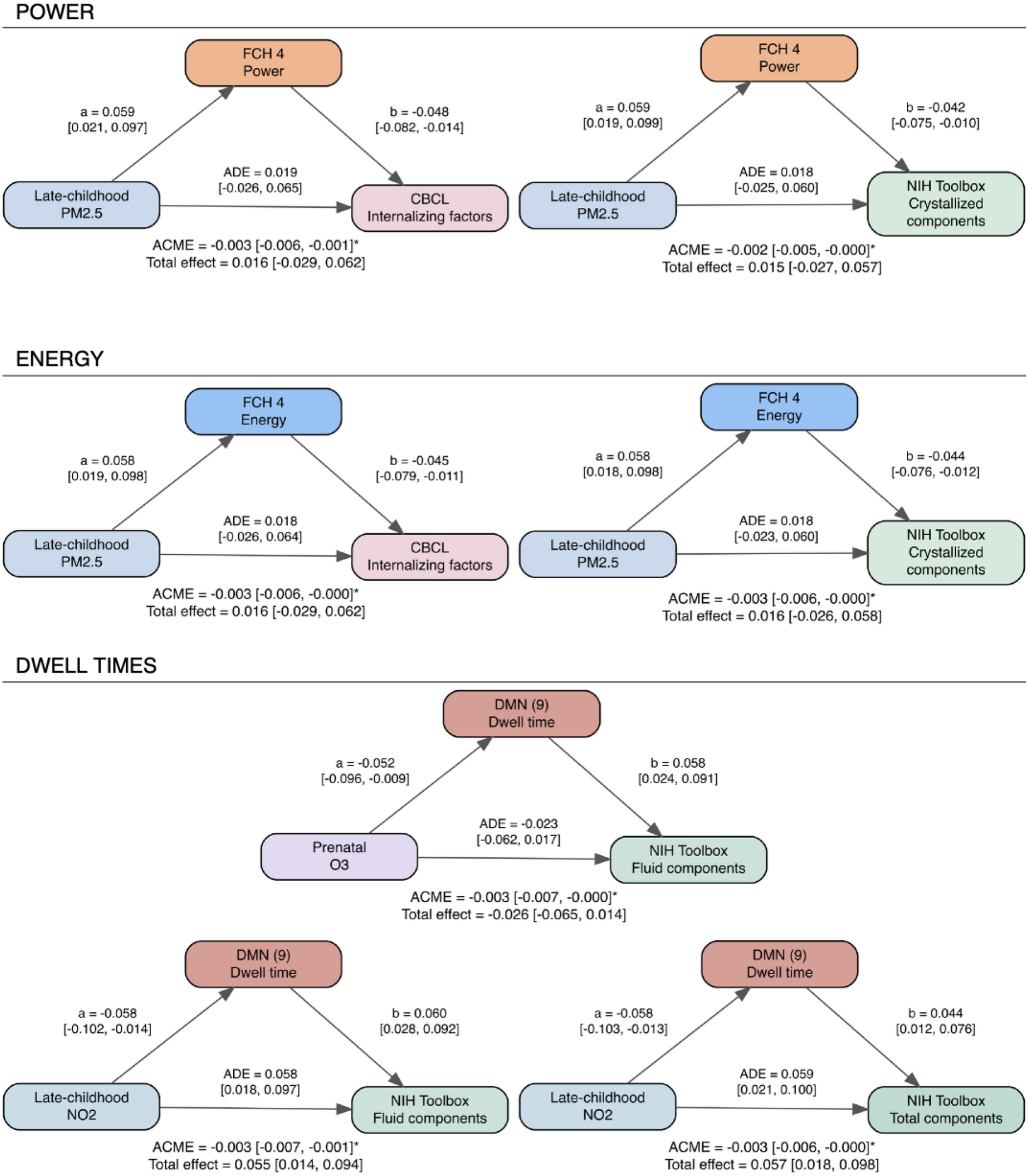
Mediation analyses of the associations between prenatal and late-childhood air pollution exposure and neurocognitive and mental health outcomes using FCH and LEiDA metrics as mediators. Significant mediation pathways involving FCH power and energy, and LEiDA dwell-times are shown. Each metric was tested as a mediator of the association between prenatal or late-childhood pollutant exposure and behavioral outcomes, including NIH Toolbox Fluid, Crystallized, and Total components age-corrected composite scores, and CBCL Internalizing and Externalizing factors. Mediation effects were estimated using Bayesian multilevel models, and path coefficients are denoted as a (X → M), b (M → Y), and the average direct effect (ADE; X → Y). The indirect effect corresponds to ACME (a × b), and the total effect is the sum of ADE and ACME. Only mediation models with a significant ACME (95% CI excluding zero) and posterior probability exceeding 0.975 after correction are displayed. PM2.5, particulate matter with aerodynamic diameter ≤2.5 μm; O3, ozone; NO2, nitrogen dioxide; DMN, default-mode network; FCH, Functional Connectome Harmonic.

Prenatal O3 exposure was indirectly associated with lower NIH Toolbox Fluid Composite scores at 9-11 years through reduced dwell-time in the default-mode network (ACME = -0.003, 95% CI [-0.007, -0.000]). The association between late-childhood PM2.5 exposure and increased power and energy in the default-mode-frontoparietal harmonic (ψ4) mediated both behavioural (CBCL Internalizing; ACME = -0.003, 95% CI [-0.006, -0.000]) and neurocognitive outcomes (NIH Toolbox Crystallized Composite; ACME = -0.002 to -0.003, 95% CI [-0.006, - 0.000]). Late-childhood NO2 exposure was indirectly associated with NIH Toolbox Fluid and Total Composite scores through default-mode dwell-time (ACME = -0.003, 95% CI [-0.006, - 0.000]) but, unlike other pathways, also showed a reliable direct effect (ADE = 0.059, 95% CI [0.021, 0.100], pd > 0.975 before correction).

## 4. Discussion

To our knowledge, this is the first study to test whether neighbourhood socioeconomic disadvantage moderates the impact of air pollution on large-scale functional brain organisation. By integrating FCH and LEiDA, we show that air pollution does not globally disrupt resting-state activity but is selectively associated with differences in spatial and temporal organisation of large-scale functional networks. Notably, associations involving harmonic power, energy, and network occupancy were conditional on neighbourhood deprivation, emerging among children in more socioeconomically disadvantaged areas, supporting the hypothesis that environmental and social adversities jointly shape neurodevelopmental vulnerability.^8^

Within the FCH framework, late-childhood PM2.5 exposure was associated with increased power and energy of the default-mode-frontoparietal harmonic (ψ4), suggesting altered recruitment of higher-order associative systems involved in executive control and internally directed cognition. O3 showed window-specific effects, with prenatal exposure associated with increased power of the limbic-temporal harmonic (ψ6) and late-childhood exposure with increased energy of the visual-sensorimotor harmonic (ψ1). Prenatal NO2 was associated with higher power and energy of ψ1. Complementary LEiDA findings indicated that air pollution also alters the temporal organisation of large-scale brain activity. Prenatal PM2.5 was associated with reduced occupancy of the visual state, while late-childhood PM2.5 was associated with increased occupancy of visual, default-mode, dorsal-attention, and frontoparietal networks following late-childhood exposure. In contrast, O3 and NO2 effects were restricted to the default-mode and visual networks, respectively.

The consistent associations between PM2.5 exposure and default-mode and visual-sensorimotor configurations may reflect altered coordination between sensory and higher-order associative systems. As childhood involves progressive refinement of sensory-transmodal interactions, these findings align with previous reports of disrupted functional integration, altered network organisation, and delayed brain maturation following air pollution exposure.^4,5,6^ However, the distinct association between O3 exposure and default-mode network occupancy may indicate distinct neurobiological pathways of functional brain maturation. The consistent association between prenatal NO2 exposure and visual-sensorimotor configurations suggests sensory systems may be among the earliest functional targets of NO2 exposure.

The presence of significant associations in both prenatal and late-childhood windows suggest that air pollution contributes to neural development across multiple developmental windows, with distinct neurodevelopmental processes differentially affected by exposure timing.^2,3^ This temporal specificity is biologically plausible as neuronal migration, synaptogenesis, myelination, network segregation and long-range functional integration occur over overlapping trajectories from foetal life through late childhood. Several biological mechanisms may underlie these alterations, with neuroinflammation considered a principal pathway. Inhaled particles may induce systemic inflammation and microglial activation, generating oxidative stress that disrupts neuronal maturation, synaptic development, and myelination.^3^ Ultrafine particles may also reach the brain directly through the olfactory pathway or indirectly by increasing blood-brain barrier permeability, while disruption of the gut-brain axis has been proposed as an additional pathway.^29^ During prenatal development, these effects may be compounded by epigenetic modifications affecting neurodevelopmental and immune-related genes, and by direct placental transfer of particulate matter, detected in cord blood and foetal tissue, potentially interfering with neuronal migration, axonal growth, and early myelination.^2^

Further, our findings suggest that susceptibility to environmental toxicity varies with neighbourhood socioeconomic disadvantage, consistent with the cumulative-risk framework, whereby chronic psychosocial stress, reduced environmental resources, and greater pollutant exposure interact to shape brain development.^8,9^ Persistent activation of stress-related neuroendocrine and inflammatory pathways may increase vulnerability to oxidative stress, while reduced access to educational and environmental resources may limit cognitive reserve and resilience. If so, strengthening these resources, for example through access to green space, housing quality, and early education, could buffer the effects of pollution.

Mediation analyses identified modest indirect effects linking prenatal and late-childhood exposure to neurobehavioral outcomes through default-mode dynamics. Prenatal O3 exposure was indirectly associated with lower Fluid Cognition scores through reduced default-mode dwell-time, consistent with the sensitivity of this network to O3 in our primary analyses. Late-childhood PM2.5 exposure was indirectly associated with lower Crystallized Cognition scores through increased ψ4 power and energy, but unexpectedly with fewer internalizing symptoms through the same pathway. This divergence at the mediator-outcome stage may reflect either a dissociation between cognitive and affective correlates of default mode-frontoparietal organisation or confounding specific to the parent-reported internalizing measure. However, both total effects were indistinguishable from zero, while direct and indirect paths had opposite signs, indicating inconsistent mediation. Late-childhood NO2 exposure showed a comparable indirect path to lower Fluid and Total Cognition scores, but the larger positive direct effect outweighed the negative indirect effect, resulting in an overall positive association that may be more consistent with residual confounding than a protective effect of exposure.

This study has several notable strengths, including a large, deeply characterized cohort with high-quality resting-state fMRI data, exposure estimates spanning prenatal and late-childhood windows, and the use of FCH and LEiDA to capture complementary aspects of the spatial and temporal organisation of the developing connectome. This approach can be applied to other environmental exposures to test whether their effects on the developing brain are spatial, temporal, or both.

Several limitations should be noted. The large, multi-site design of ABCD introduces heterogeneity in data acquisition and quality. Differences across scanners, sites, and head motion may contribute to variability in functional connectivity measures, and batch effects may persist despite quality control and site adjustment. Because site is also related to geography and thus to exposure, residual site-related variance may partly confound the associations with air pollution. Although the data-driven selection of LEiDA states yielded a parsimonious solution, replication in independent cohorts is needed to evaluate its generalisability. As metrics were acquired cross-sectionally, the temporal ordering implied by our mediation models is assumed rather than observed; this is particularly acute for late-childhood exposure, where exposure, mediator, and outcome were assessed concurrently, and these analyses should be regarded as exploratory. Exposure estimates reflect modelled ambient concentrations at the primary residence rather than personal exposure, and neighbourhood disadvantage was indexed at census-tract resolution; both may introduce measurement error, which can attenuate the real associations. Indirect effects were substantially smaller than exposure-brain associations and embedded in total associations that were null of unexpected signs. Overall, whether the observed effects accumulate over development can not be determined from this cross-sectional design and requires longitudinal designs with repeated exposure and imaging assessments. These findings should therefore be considered a basis for further hypotheses and require a replication.

If replicated, these findings support targeting air quality as a determinant of child brain development and prioritising emission-reduction and greening measures especially in the socioeconomically disadvantaged communities, where exposure-related differences were most pronounced.^3^ Given the chronic and near-universal nature of exposure, our results support population-level exposure reduction, rather than individual-level screening, as the findings show that even modest effects may have appreciable population-level consequences. Our findings show that the associations between air pollution and functional brain organisation vary with neighbourhood disadvantage, suggesting that social context might shape how pollution affects the developing brain. Such evidence supports environmental and social policies grounded in environmental justice and aligns with Sustainable Development Goals 3 and 10.^3,30^

## Acknowledgments

The authors wish to acknowledge CSC – IT Centre for Science, Finland, for generous computational resources.

## Author contributions

AB - Data curation, Formal analysis, Writing, Review & Editing

JJT - Conceptualization, Resources, Data curation, Funding acquisition, Review & Editing

IS - Data curation, Review & Editing

AJ - Data curation, Software

RL - Data curation, Review & Editing

ABa; MP; MV; EM; PB; SN; JC; SA; MLK - Review & Editing

ILCMW - Conceptualization, Methodology, Data curation, Formal analysis, Supervision, Writing, Review & Editing

## Data, code, and materials availability

Anonymized data from the Adolescent Brain Cognitive Development (ABCD) Study are released annually and made available to the research community. Information on accessing ABCD data through the National Data Archive (NDA) is provided on the ABCD Study data-sharing website (https://abcdstudy.org/scientists_data_sharing.html), with instructions for creating an NDA study available at https://nda.nih.gov/training/modules/study.html. The ABCD data repository is dynamic and continues to expand over time. The data used in this study were obtained from the ABCD Study (https://www.nbdc-datahub.org). Raw data are accessible via the NDA (https://nda.nih.gov/abcd).

All codes used in the present study and in our previous one (where we characterized FCH and LEiDA in the ABCD population) are openly available via a public GitHub repositories (https://github.com/isawig/ABCD_brain-dynamics_analyses; https://github.com/aurberto/ABCD_brain-pollution_brms). Bash scripts were used for data download, preprocessing, and for the preparation of analysis pipelines and inputs for connectome analyses. MATLAB code was used to perform FCH and LEiDA modelling. R scripts were used for all statistical analyses.

## Declaration on AI use

In alignment with Committee on Publication Ethics (COPE) guidelines, Generative AI and AI-assisted technologies were utilized during the preparation of this manuscript solely for supporting tasks, including language refinement, code optimization, and literature review organisation. AI tools are not listed as authors, as legal and ethical accountability rests solely with the human contributors. The authors independently reviewed, verified, and validated all AI-assisted outputs, data, and citations to ensure scientific integrity and accuracy. The authors retain full responsibility for the final content of this manuscript.

