## Supplementary Materials for "Socioeconomic disadvantage moderates the association between air pollution and functional brain organisation in late childhood"


Aurora Berto et al.,
*Corresponding author email: ilmawi@utu.fi

### Table of Contents



- **Introduction ... 2**
- **1. Methods ... 2**
  - 1.1 MRI processing and connectome analysis ... 2
    - 1.1.1 Functional Connectome Harmonics (FCH) ... 2
    - 1.1.2 Leading Eigenvector Dynamics Analysis (LEiDA) ... 4
    - 1.1.3 Selection of the optimal number of clusters (K) ... 5
  - 1.2 Statistical analyses ... 6
    - 1.2.1 Software used for the analyses ... 6
    - 1.2.2 Linear model fitting and model comparison ... 6
    - 1.2.3 Mediation analysis ... 7
    - 1.2.4 Coefficients standardization and correction for multiple comparisons ... 8
- **2. Results ... 9**
  - 2.1 Variables distributions ... 9
  - 2.2 Linear model fitting and model comparison ... 13
    - 2.2.1 Out-of-sample model comparison using LOO-CV ... 13
    - 2.2.2 Statistical inference from the best-performing models ... 15
  - 2.3 Mediation analysis ... 21

### Introduction

This document provides additional information and results complementing those presented in the main manuscript, offering further details on the methods, analytical framework, and findings.

The first chapter, **Methods**, provides an expanded description of the connectome analysis frameworks implemented (FCH and LEiDA), including the data-driven approach used to determine the optimal number of clusters. This chapter also details the statistical framework and models applied throughout the analyses.

The second chapter, **Results**, presents additional descriptive analyses, including variable distributions, covariate visualizations across pollution, neurocognitive, and mental health domains, and a representation of FCH and LEiDA metrics distributions. It also reports supplementary statistical results, including model comparison stacking weights, regression coefficients and visualizations of conditional effects for significant associations across metrics (posterior probability, $pd > 0.975$ before correction for multiple comparisons), and complete mediation analysis results for both the prenatal and the late-childhood exposure window.

### 1. Methods

#### 1.1 MRI processing and connectome analysis

##### 1.1.1 Functional Connectome Harmonics (FCH)

Figure S1 provides a comprehensive overview of the FCH pipeline, whereas formulas to derive power and energy metrics are reported right below.

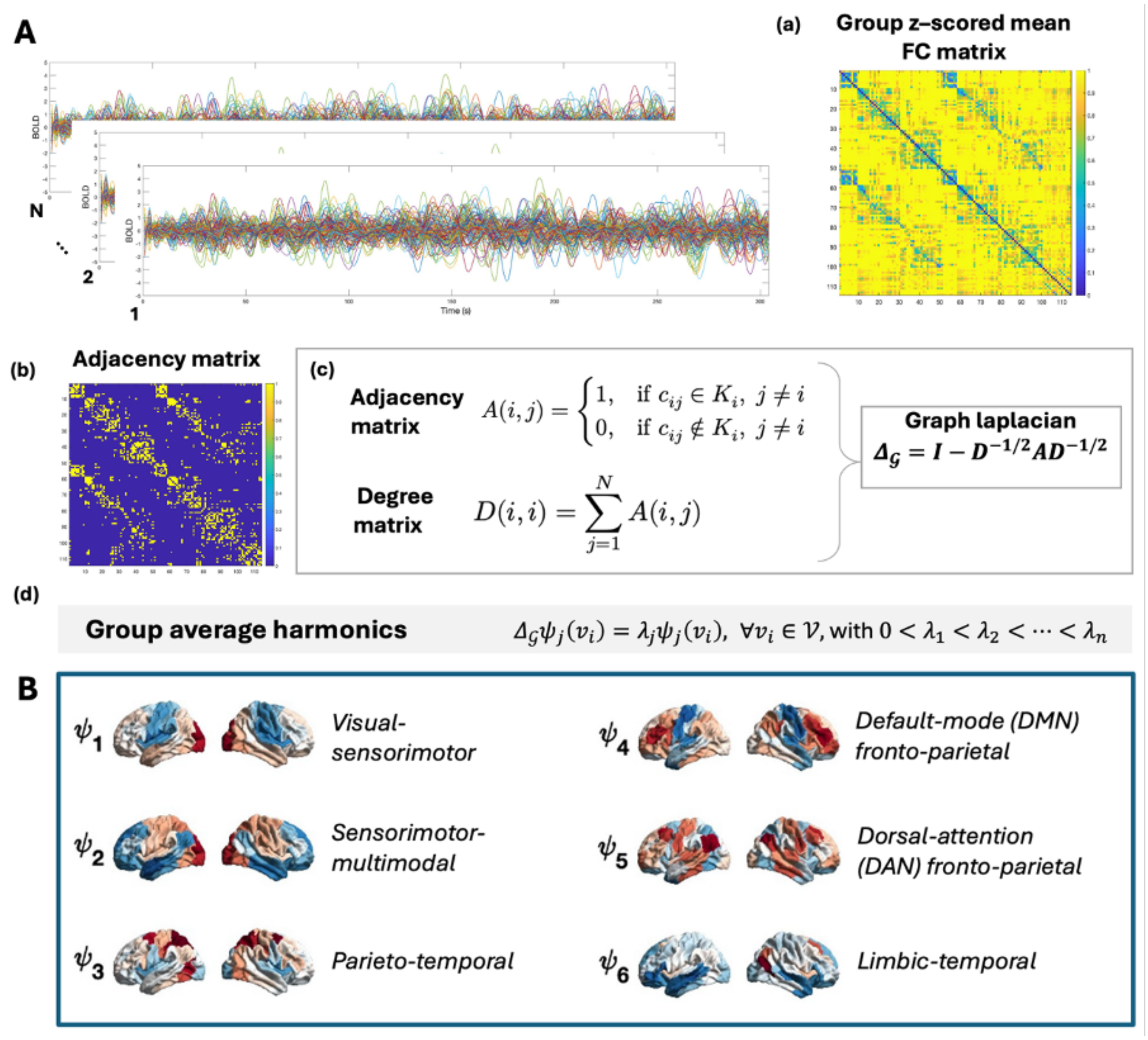


**Figure S1. Functional Connectome Harmonics (FCHs) derived from rs-fMRI. A,** Overview of FCH pipeline for identifying connectome harmonics from resting-state fMRI signal of 6,624 preadolescents (a-f). **a,** Standardized time courses from all subjects are concatenated, and pairwise correlations between brain regions are computed to obtain the group-level functional connectivity (FC) matrix. **b,** The adjacency matrix is derived from the group FC matrix. **c,** Adjacency and degree matrices are used to build the graph Laplacian, a discrete approximation of the Laplacian operator. **d,** The Laplacian decomposition yields harmonic modes ordered by increasing spatial frequency, representing the main axes of functional organisation**. B,** The first six low-frequency harmonics are mapped onto cortical surfaces, revealing spatially distributed harmonic patterns across the brain. ψ1, visual-sensorimotor harmonic; ψ2, sensorimotor-multimodal harmonic; ψ3, parieto-temporal harmonic; ψ4, default-mode-frontoparietal harmonic; ψ5, dorsal-attention-frontoparietal harmonic; ψ6, limbic- temporal harmonic.

For each subject, power and energy metrics are derived from FCHs.

**Power.** The power of a harmonic brain state reflects the strength of its activation at a given time point in the fMRI data. For each connectome harmonic $\psi_k$, with $k \in [1, ..., N]$, the power at time $t$ is computed as:

$$P(\psi_k, t) = |\alpha_k(t)|$$

where the temporal activity $\alpha_k(t)$ of each connectome harmonic $\psi_k$ was estimated by projection of $\boldsymbol{F}(v, t)$ onto that harmonic. This measure quantifies how strongly the cortical activity projects onto a given harmonic at a specific moment. The total power of a harmonic state is obtained by summing its contributions across all time points.

**Energy.** The energy of a connectome harmonic represents its frequency-weighted contribution to cortical dynamics. It combines the instantaneous power of a harmonic with its intrinsic frequency, captured by the eigenvalue $\lambda_k$. Formally, the energy of a harmonic brain state $\psi_k$ at time $t$ is defined as:

$$E(\psi_k, t) = |\alpha_k(t)|^2 \lambda_k^2$$

While the total energy of brain activity for any given time point $t$ is given by the sum of energy for each instant and quantifies how dynamic and spatially distributed the cortical activity is, weighted by the harmonic frequencies. A more detailed description of the analytical formulations is provided in our previous work (**Mariani Wigley et al., 2026**).

##### 1.1.2 Leading Eigenvector Dynamics Analysis (LEiDA)

Figure S2 provides a comprehensive overview of the LEiDA framework, together with the centroids’ representation for K = 13. Formulas that describe fractional occupancy and dwell times, derived for each subject, are reported below.

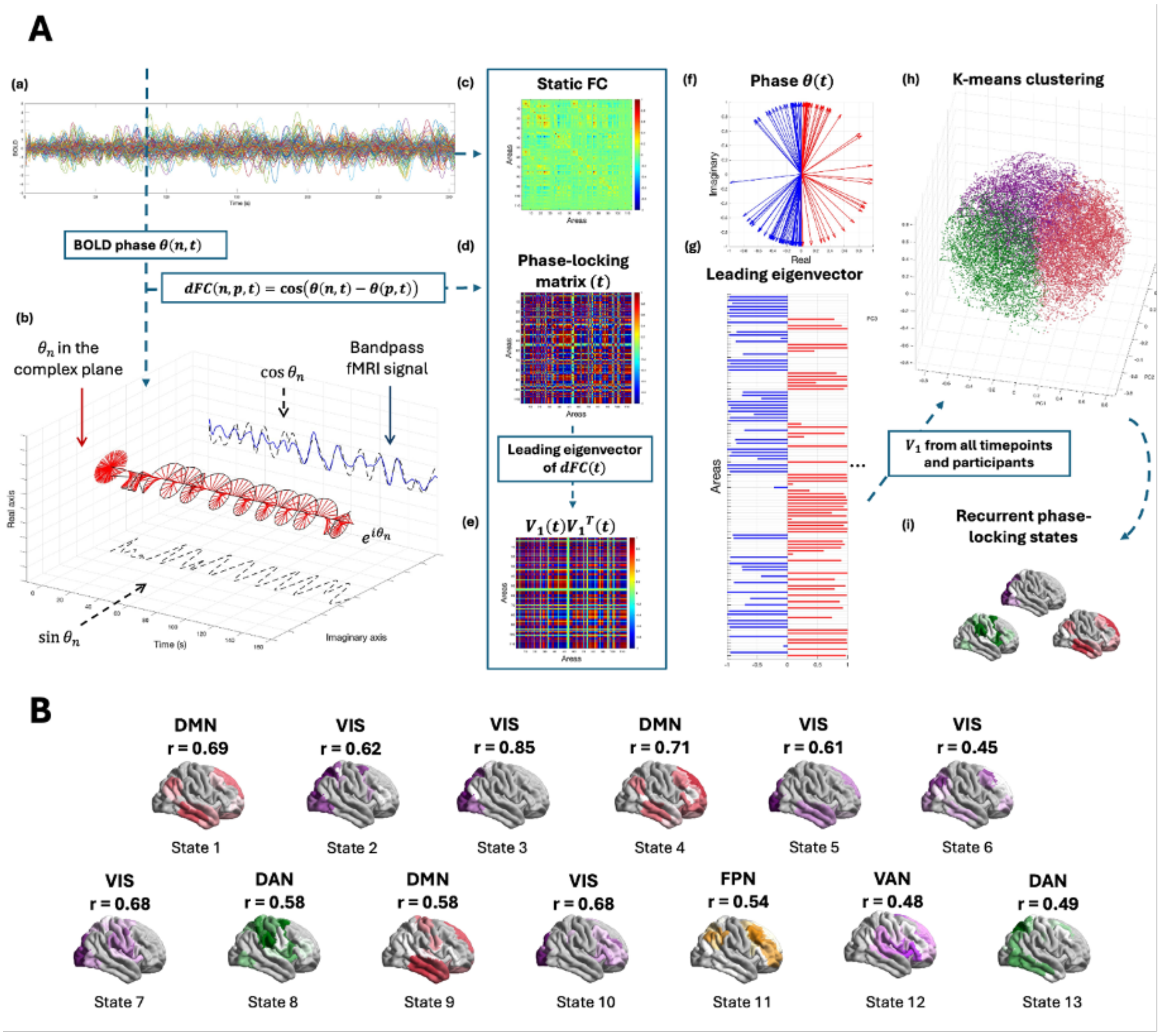


**Figure S2. Identification of recurrent whole-brain phase-locking states using LEiDA and visualization of the optimal clustering solution (K) centroids. A,** Overview of the LEiDA pipeline for identifying recurrent PL states from resting-state fMRI of 6,624 preadolescents (a-i). **a,** Resting-state BOLD signals from a representative participant across $N = 114$ brain regions. **b,** BOLD signals are band-pass filtered (0.01– 0.1 Hz) and Hilbert-transformed to extract instantaneous phases. **c,** Static functional connectivity (sFC) matrix is computed as pairwise correlations between BOLD signals over the whole scan. **d,** Phase Coherence Connectivity, defined as the cosine of phase differences between regions pairs, is used to compute dynamic functional connectivity (dFC). **e,** The leading eigenvector V1(t) captures the dominant connectivity pattern of dFC(t) and allows the reconstruction of the principal PL configuration via the outer product. **f,** For each sampling time, instantaneous phases across all regions can be visualized in the complex plane; with orientation and color of the arrows reflecting the sign of elements of V1(n,t) (red, positive; blue, negative). **g,** V1(t) summarizes the dominant phase alignment pattern, with regions oscillating in phase or anti-phase with the global configuration. **h,** Leading eigenvectors obtained for each sampling rate are concatenated and submitted to k-means clustering, which groups them into k recurrent PL states; centroids for $k = 3$ are shown, in a three-dimensional representation obtained from applying principal component analysis (PCA). **i,** Centroids reveal distinct large-scale phase-locking configurations across the brain. **B,** Visualization of the centroids corresponding to the optimal K solution, as identified by the multi-criteria evaluation of clustering solutions. Centroids are ordered according to their probability of occurrence and color-coded based on the resting-state network showing the strongest association. Pearson correlation coefficients (r) are reported. All centroids were assigned to a resting-state network, with none falling below the significance threshold ($r < 0.4$). FC, functional connectivity; DMN, default-mode network; VIS, visual network; DAN, dorsal-attention network; FPN, frontoparietal network; VAN, ventral-attention network.

**Fractional occupancy.** Fractional occupancy is defined as the number of times when the trajectory $x(t)$ is assigned to each of the defined clusters $R^{\alpha}$ divided by the total number of time points $T$, assuming stationarity within each scan (as subjects are in resting-state). It can be formulated as:

$$\Pi_{\alpha}^{(S)} = \frac{1}{T}\sum_{t=1}^{T} \chi[x(t) \in R^{\alpha}]$$

where $\chi$ is the indicator function, i.e. $\chi(A) = 1$ if the event $A$ is true, $\chi(A) = 0$ otherwise and $T$ is the number of timepoints corresponding to each fMRI scan ($S$).

**Dwell-times**. Dwell-time is defined as the mean of all the consecutive periods of each state and is used to describe the average time periods when a given PL state $\alpha$ is being visited in each fMRI scan $S$. It can be formulated as follows:

$$DT_{\alpha}^{(S)} = \frac{1}{p_{\alpha}}\sum_{1}^{p_{\alpha}} C_{p\alpha}$$

where $DT_{\alpha}$ is the dwell time of PL state $\alpha$, $p_{\alpha}$ is the number of consecutive periods assigned to PL state $\alpha$ and $C_{p\alpha}$ is the duration of each consecutive period. Also here, a more detailed description of the analytical formulations is provided in our previous work (**Mariani Wigley et al., 2026**).

##### 1.1.3 Selection of the optimal number of clusters (K)

Based on the correlations computed between LEiDA centroids across all tested values of K=2-20 and reference resting-state networks, we developed a data-driven procedure to identify the optimal number of clusters K to be retained for subsequent analyses, trying to overcome limitations of traditional approaches as Silhouette score, which tend to favour very small values of K and are poorly suited to capture the complexity of dynamic functional brain states. Our approach defines the optimal K as the solution that simultaneously:

1. captures the largest number of RSNs
2. minimizes redundancy among centroids associated with the same network
3. maximizes spatial alignment between centroids and canonical RSNs.

The algorithm returns the optimal K as the solution that maximizes a composite cost function J, which integrates these components to a penalty term, whose aim is to discourage overly complex solutions. All metrics were normalized to the [0, 1] range.

**Alignment.** Alignment (A) quantifies how well a given clustering solution captures canonical RSNs. It is defined as the combination of two normalized components:

- Mean alignment ($A_{mean}$): for each K, is the average of the correlation values between each LEiDA centroid and the assigned RSN.
- Alignment difference ($A_{diff}$): is the difference between the highest and the lowest centroid-to-RSN correlation within a given K.

**Coverage.** Coverage (C) quantifies the proportion of seven resting-state networks represented in each clustering solution and is defined as the number of unique configurations assigned to centroids divided by seven. This reflects the diversity of functional states captured by each K solution.

**Evenness.** Evenness (E) is an entropy-based measure assessing whether resting-state networks assignments are evenly distributed across centroids or dominated by a small number of networks. Therefore, it increases when centroids are more uniformly distributed across all resting-state networks and decreases when one or few are over-represented.

**Cost function.** The final cost function J combines the above components as follows:

$$J = w_A(A_{n,mean} + 0.1 \cdot A_{n,diff}) + w_C C_n + w_E E_n + log\frac{1}{K}$$

where $A_{n,mean}$, $A_{n,diff}$, $C_n$ and $E_n$ are the normalized alignment, coverage and evenness metrics respectively, and $w_A$, $w_C$ and $w_E$ are weighting coefficients; and $\boldsymbol{\lambda}$ controls the strength of the penalty applied to larger values of K. The logarithmic penalty term discourages overly complex clustering solutions while preserving sensitivity to meaningful increases in network representation. In our implementation, we manually set parameter values to: $w_A = 0.5$, $w_C = w_E = 0.25$, and $\boldsymbol{\lambda} = 0.001$, based on how we wanted each contribute to weight in our final estimation, and how much we wanted to penalize larger K solutions.

**Optimal K solution.** This method identified K = 13 as the optimal number of partitions, therefore being the best solution in providing a trade-off between alignment with RSNs, coverage of RSNs and network evenness, as reflected by the highest value of the cost function J(K).

**Rationale behind.** The rationale underlying this framework was to avoid two common strategies that may be suboptimal for the present application: (i) performing statistical analyses across all tested K solutions, which substantially increases model complexity and the burden of multiple comparisons, and (ii) selecting a single K solely based on previous literature, which may fail to capture relevant functional states. For example, some clustering solutions may represent only a subset of the canonical resting-state networks, potentially overlooking meaningful patterns of brain dynamics. We also considered selecting individual states from different K solutions. However, this approach was not pursued because it would disrupt the intrinsic relationships among centroids belonging to the same clustering partition. LEiDA-derived metrics such as fractional occupancy are defined relative to the complete set of states within a given K solution, where state occupancies collectively sum to one. Preserving this internal structure was considered important for subsequent statistical modelling. Given the primary aim of the study, to investigate associations between LEiDA-derived dynamic connectivity metrics and multiple environmental factors, the proposed framework provided a principled compromise between representational completeness, interpretability, and statistical tractability.

#### 1.2 Statistical analyses

##### 1.2.1 Software used for the analyses

All analyses were implemented in R (version 4.5.0; RStudio version 2025.05.0+496; R Core Team 2025) and run on the CSC – IT Center for Science high-performance computing infrastructure Puhti. Linear models were run using 8 CPUs and 64 GB of memory, and required approximately 6-8 hours per model set, whereas model comparison required about 1 hour per set. Mediation analyses were run using 4 CPUs and 32 GB of memory and required 1-2 hours per model.

##### 1.2.2 Linear model fitting and model comparison

For each pollutant and exposure window, three models were compared: a null model with only the intercept; a pollutant-only model including prenatal or late-childhood exposure to PM2.5, O3, or NO2 as the sole predictor; and a fully-adjusted model including age, sex, pubertal status, ethnicity, and birth weight as covariates, together with the pollutant × ADI interaction term. The site was included as a random effect in the latter two models.

Power, energy, and dwell-time were modelled using Bayesian multivariate Gaussian multilevel regression, with each outcome specified by its own regression equation and all outcomes estimated jointly within a single Bayesian framework (**Code Snippet 1**). The same model formulation was used for FCH and dwell-time outcomes across the null, pollutant-only, and fully adjusted models, and across both exposure windows.

```r
fit3 <- brm(
  formula = bf(Harmonics_power1 ~ reshist_addr1_pm25_prenatal_avg*reshist_addr1_adi_quint + demo_sex_v2 +
                 pubertal_dev_score + interview_age + race_ethnicity + birth_weight_kg + (1|site)) +
    bf(Harmonics_power2 ~ reshist_addr1_pm25_prenatal_avg*reshist_addr1_adi_quint + demo_sex_v2 +
         pubertal_dev_score + interview_age + race_ethnicity + birth_weight_kg + (1|site)) +
    bf(Harmonics_power3 ~ reshist_addr1_pm25_prenatal_avg*reshist_addr1_adi_quint + demo_sex_v2 +
         pubertal_dev_score + interview_age + race_ethnicity + birth_weight_kg + (1|site)) +
    bf(Harmonics_power4 ~ reshist_addr1_pm25_prenatal_avg*reshist_addr1_adi_quint + demo_sex_v2 +
         pubertal_dev_score + interview_age + race_ethnicity + birth_weight_kg + (1|site)) +
    bf(Harmonics_power5 ~ reshist_addr1_pm25_prenatal_avg*reshist_addr1_adi_quint + demo_sex_v2 +
         pubertal_dev_score + interview_age + race_ethnicity + birth_weight_kg + (1|site)) +
    bf(Harmonics_power6 ~ reshist_addr1_pm25_prenatal_avg*reshist_addr1_adi_quint + demo_sex_v2 +
         pubertal_dev_score + interview_age + race_ethnicity + birth_weight_kg + (1|site)),
  data = data,
  family = gaussian(),
  cores = 8,
  seed = 1
)
```

**Code snippet 1**. Formulation of fully adjusted model with ADI x pollution interaction term, to predict power from prenatal PM2.5 exposure along with the full set of covariates and site as random effect. Equal model formulation has been adopted for FCH and dwell times, null and pollutant-only models, and for both exposure windows.

LEiDA fractional occupancies were modelled using a Dirichlet likelihood to account for their bounded, compositional nature. Prior to modelling, values were adjusted and renormalized to lie within the open interval (0, 1) while preserving the constraint that occupancies sum to 1 across states. All states were again estimated jointly within a single Bayesian framework (**Code Snippet 2**), with the same formulation applied to the null, pollutant-only, and fully adjusted models, and to both exposure windows.

```r
fit3 <- brm(
  formula = cbind(P_k13c1, P_k13c2, P_k13c3, P_k13c4, P_k13c5, P_k13c6, P_k13c7,
                  P_k13c8, P_k13c9, P_k13c10, P_k13c11, P_k13c12, P_k13c13)
  ~ reshist_addr1_pm25_prenatal_avg*reshist_addr1_adi_quint + demo_sex_v2 +
    pubertal_dev_score + interview_age + race_ethnicity + birth_weight_kg + (1|site),
  data = data_rescaled,
  family = dirichlet,
  cores = 8, seed = 1,
  prior = priors
)
```

**Code snippet 2**. Formulation of fully adjusted model with ADI x pollution interaction term, to predict fractional occupancy from prenatal PM2.5 exposure, along with the full set of covariates and site as random effect. Equal model formulation has been adopted for fractional occupancy null and pollutant-only models, and for both exposure windows.

Posterior distributions were estimated using four parallel MCMC chains. Within each model set, performance was compared via LOO-CV, and Bayesian stacking weights were computed to quantify each model's relative predictive contribution, with weights ranging from 0 to 1 and summing to 1 across the compared models. The model with the highest stacking weight was retained for inference (**Code Snippet 3**).

```r
looList <- list(fit0 = loo(fit0), fit1 = loo(fit1), fit3 = loo(fit3))
W <- loo_model_weights(looList)
```

**Code snippet 3**. Model comparison was run between the null model, the pollutant-only one and the fully adjusted one with added pollutant x ADI interaction term. Model performances were compared using LOO-CV and the relative contribution of each model was evaluated via Bayesian stacking weights.

##### 1.2.3 Mediation analysis

The mediation framework comprised three Bayesian multilevel Gaussian regression models, representing the exposure-mediator (X → M; path a; X = pollutant), mediator-outcome (M → Y; path b; M = brain metric; Y = NIH Toolbox or CBCL score), and direct exposure-outcome (X → Y; average direct effect, ADE) relationships. The indirect effect was estimated as the average causal mediation effect (ACME = a × b), and the total effect as ADE + ACME. For each connectome-derived measure, a single FCH harmonic or LEiDA state was entered as the mediator, with all three paths estimated jointly within one Bayesian model, adjusting for age, sex, pubertal status, ethnicity, birth weight, and ADI. A separate model was fitted for each combination of mediator, pollutant, exposure window, and outcome. All models used four parallel chains, four cores, 4,000 iterations per chain (1,000 warm-up), adapt_delta = 0.95, max_treedepth = 15, seed = 1, and refresh = 0. Evidence for mediation was inferred when the 95% CI of the ACME excluded zero.

##### 1.2.4 Coefficients standardization and correction for multiple comparisons

In moderation models, coefficients from the Gaussian-family outcomes (power, energy, dwell-time) were standardized as:

$$\beta_{std} = \frac{\beta}{\sigma}$$

where $\beta$ is the unstandardized coefficient and $\sigma$ the residual standard deviation.
Coefficients from the Dirichlet-family outcome (fractional occupancy) were standardized as:

$$\beta_{std} = \beta \, \sigma_{pred}$$

where $\sigma_{pred}$ is the standard deviation of the predictor. For mediation models, all coefficients were standardized as:

- $a_{std} = a \frac{\sigma_X}{\sigma_M}$
- $b_{std} = b \frac{\sigma_M}{\sigma_Y}$

- $c_{std} = ADE_{std} = c\frac{\sigma_X}{\sigma_Y}$
- $ACME_{std} = (ab)\frac{\sigma_X}{\sigma_Y}$
- $total_{std} = (ab + c)\frac{\sigma_X}{\sigma_Y}$

where $a$, $b$, and $c$ are the unstandardized coefficients for the exposure-mediator, mediator- outcome, and exposure-outcome (ADE) paths, respectively; $ab$ is the unstandardized indirect effect (ACME); $ab + c$ is the unstandardized total effect; and $\sigma_X$,$\sigma_M$,$\sigma_Y$ are the standard deviations of exposure, mediator, and outcome, respectively.

Correction for multiple comparisons was performed using the pd.adjust() function from the *multibayes* R package, applied separately within each group of models corresponding to the same connectome-derived metric, independently for moderation and mediation analyses (**Code Snippet 4**). The parameter pi0 = 0.7 was set in line with prior publications (**Calderan et., 2026**).

```r
pd <- pd.adjust( draws = draws_pd_df, pi0 = 0.7, null.value = 0 )
```

**Code snippet 4**. Correction for multiple comparisons was performed using the pd.adjust() function from the multibayes package in R.

### 2. Results

#### 2.1 Variables distributions

**Table S1a. Pollutant concentrations by ADI quintile, mean ± SD [min, max]**

| Pollutant ($\mu g/m^3$) | Q1 | Q2 | Q3 | Q4 | Q5 |
|---|---|---|---|---|---|
| Prenatal $PM_{2.5}$ | 11.20 ± 2.55 [3.34, 20.53] | 10.77 ± 2.50 [4.50, 17.17] | 10.26 ± 2.28 [5.11, 17.88] | 10.76 ± 2.20 [4.28, 17.47] | 11.16 ± 2.46 [4.42, 17.91] |
| Prenatal $NO_2$ | 28.78 ± 9.04 [4.38, 56.10] | 27.83 ± 9.79 [2.81, 52.10] | 26.45 ± 10.51 [3.43, 53.51] | 26.74 ± 10.38 [2.04, 52.67] | 23.22 ± 7.95 [4.21, 48.68] |
| Prenatal $O_3$ | 39.62 ± 4.77 [29.00, 56.27] | 40.67 ± 5.45 [29.38, 59.67] | 40.98 ± 4.87 [30.10, 57.52] | 40.64 ± 4.89 [29.48, 58.11] | 39.66 ± 4.30 [30.47, 57.35] |
| Late-childhood $PM_{2.5}$ | 7.49 ± 1.54 [2.26, 12.46] | 7.24 ± 1.59 [3.24, 12.76] | 7.33 ± 1.49 [3.47, 12.96] | 7.80 ± 1.31 [3.81, 15.90] | 8.24 ± 1.37 [1.72, 13.69] |
| Late-childhood $NO_2$ | 19.71 ± 5.32 [5.30, 34.51] | 19.38 ± 6.00 [2.89, 34.55] | 18.86 ± 6.10 [1.99, 33.96] | 19.28 ± 5.90 [3.71, 33.51] | 17.82 ± 5.09 [2.32, 35.31] |
| Late childhood $O_3$ | 41.80 ± 4.31 [31.81, 52.30] | 41.91 ± 4.40 [31.82, 55.95] | 42.16 ± 4.63 [32.62, 54.53] | 41.52 ± 4.77 [29.85, 55.54] | 41.29 ± 4.51 [33.34, 52.17] |

**Table S1b. Differences and linear trend across ADI quintiles, and correlation with ADI percentile (N = 3,298)**

| Pollutant ($\mu g/m^3$) | ANOVA $\eta^2$ (p-FDR) | Welch p-FDR | Kruskal-Wallis $\varepsilon^2$ (p-FDR) | $\beta$ per quintile (FDR-p) | Spearman $\rho$ (FDR-p) |
|---|---|---|---|---|---|
| Prenatal $PM_{2.5}$ | 0.020 ($p < 0.001$) | $p < 0.001$ | 0.021 ($p < 0.001$) | -0.036 ($p = 0.287$) | -0.026 ($p = 0.144$) |
| Prenatal $NO_2$ | 0.033 ($p < 0.001$) | $p < 0.001$ | 0.034 ($p < 0.001$) | -1.168 ($p < 0.001$) | -0.179 ($p < 0.001$) |
| Prenatal $O_3$ | 0.013 ($p < 0.001$) | $p < 0.001$ | 0.011 ($p < 0.001$) | 0.056 ($p = 0.364$) | 0.025 ($p = 0.144$) |
| Late-childhood $PM_{2.5}$ | 0.051 ($p < 0.001$) | $p < 0.001$ | 0.057 ($p < 0.001$) | 0.187 ($p < 0.001$) | 0.171 ($p < 0.001$) |
| Late-childhood $NO_2$ | 0.012 ($p < 0.001$) | $p < 0.001$ | 0.0121 ($p < 0.001$) | -0.367 ($p < 0.001$) | -0.089 ($p < 0.001$) |
| Late childhood $O_3$ | 0.004 ($p < 0.01$) | $p < 0.05$ | 0.005 ($p < 0.01$) | -0.127 ($p < 0.05$) | -0.055 ($p < 0.01$) |

**Table S2. Pollutant concentrations by quintile of the Area Deprivation Index (ADI; Q1 = least, Q5 = most disadvantaged).** Differences across quintiles were tested with one-way ANOVA ($\eta^2$), Welch’s ANOVA, and Kruskal-Wallis test ($\varepsilon^2$). Linear trends were estimated by regressing concentration on quintiles (Q1-Q5); $\beta$ is the change in concentration per quintile (units: PM2.5 $\mu g/m^3$; NO2 and O3 ppb). Spearman’s $\rho$ refers to the correlation with continuous ADI percentile. All p-values are FDR-corrected (Benjamini-Hochberg) across the six pollutants, separately for each test.

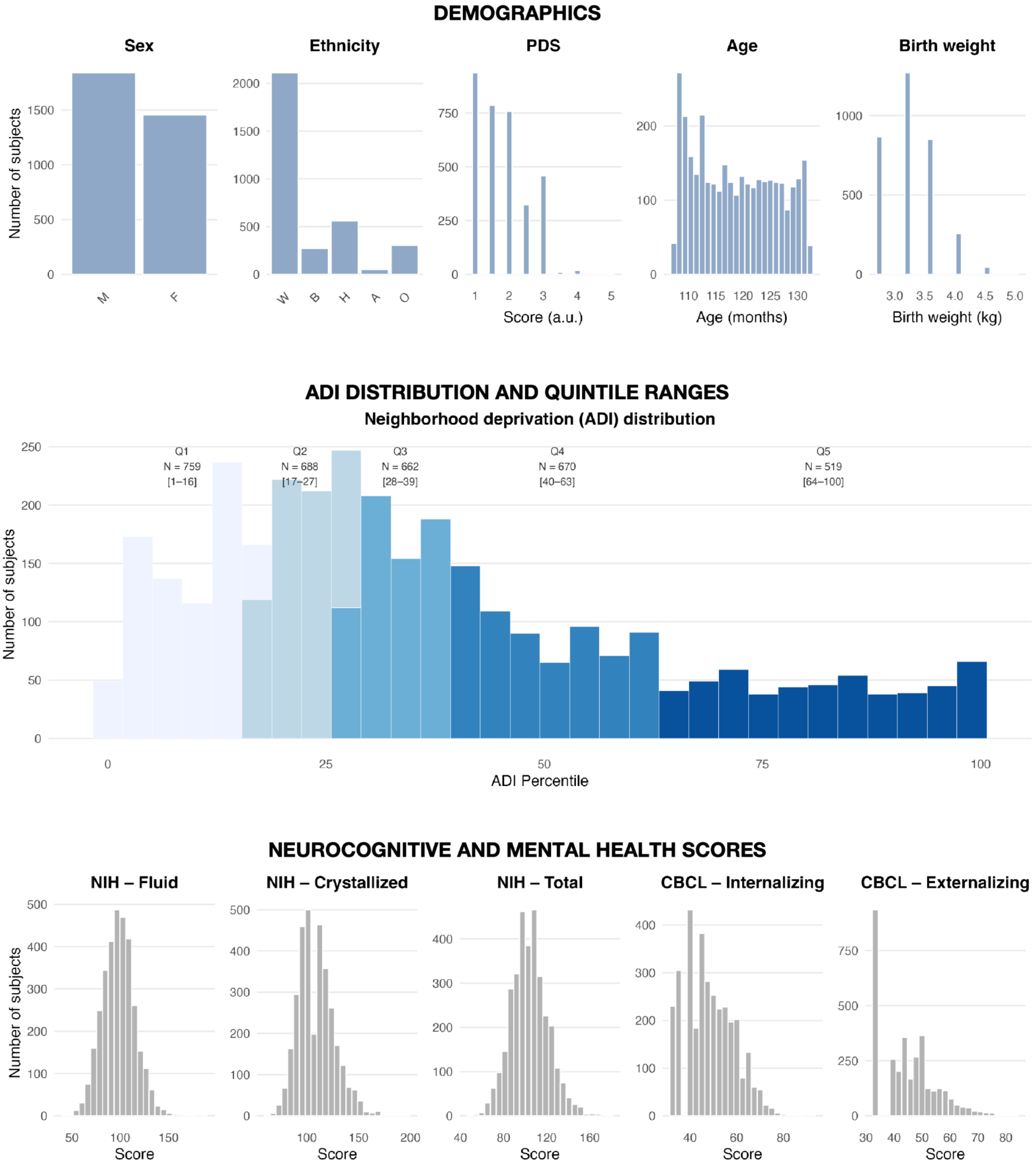


**Figure S3. Distribution of demographic, developmental and neurobehavioral variables in the final analytical sample.** The final analytical sample consisted of 3,298 participants selected from the subset of subjects with successfully processed connectome data (N = 6,624) and complete data for all variables and covariates of interest. The figure displays the distributions of demographic and developmental covariates and neurocognitive and mental health measures. Emphasis is given to the Area Deprivation Index (ADI), shown both as a continuous variable and as a categorical variable divided into five quintiles, with different colours indicating the quintile cutoffs based on the sample distribution. PM2.5, particulate matter with aerodynamic diameter $\leq$ 2.5 µm; O3, ozone; NO2, nitrogen dioxide; PDS, Pubertal Development Scale; ADI, Area Deprivation Index; a.u., arbitrary units.

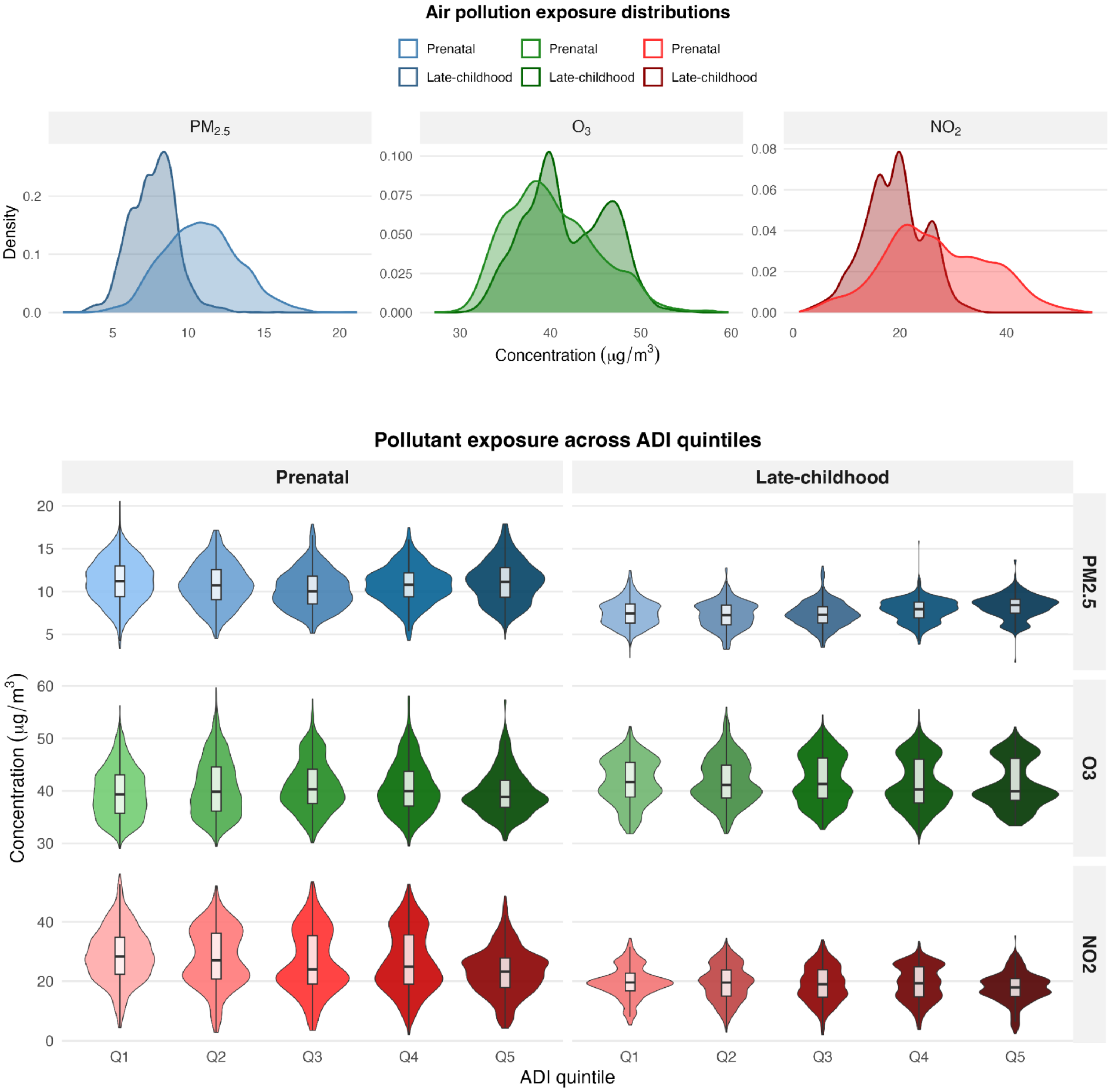


**Figure S4. Distribution of air pollution exposure variables in the final analytical sample.** The final analytical sample consisted of 3,298 participants selected from the subset of subjects with successfully processed connectome data (N = 6,624) and complete data for all variables and covariates of interest. The figure displays the distributions of prenatal and late-childhood exposure levels to air pollutants (PM2.5, O3, and NO2) on the all cohort and divided by ADI quintiles. PM2.5, particulate matter with aerodynamic diameter $\leq$ 2.5 µm; O3, ozone; NO2, nitrogen dioxide; ADI, Area Deprivation Index.

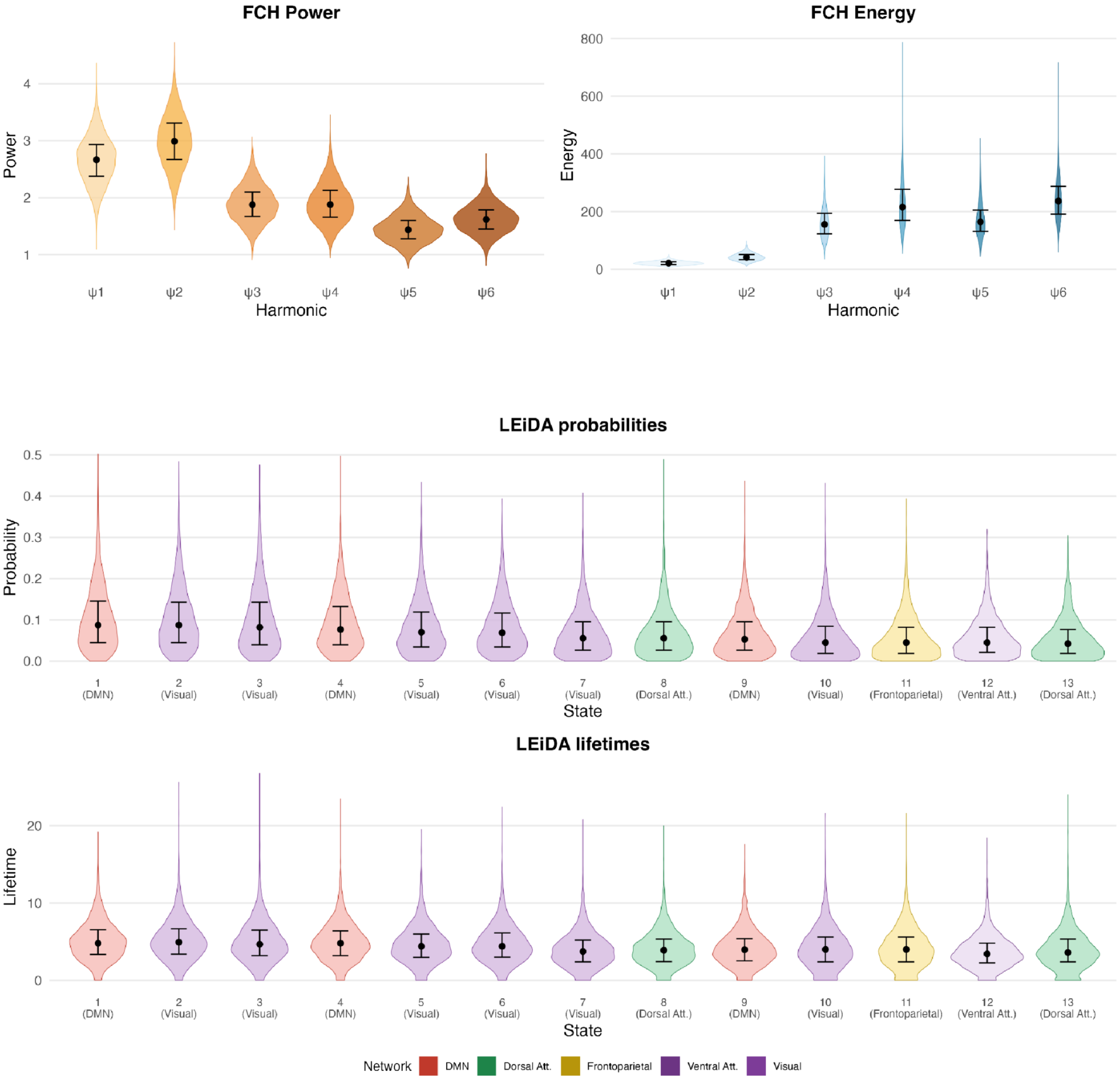


**Figure S5. FCH and LEiDA metrics characterization.** FCH identified six low-frequency gradients capturing the principal modes of large-scale functional organisation in the preadolescent brain. These gradients represented visual-sensorimotor ($\psi 1$), sensorimotor-multimodal ($\psi 2$), parieto-temporal ($\psi 3$), default mode-frontoparietal ($\psi 4$), dorsal attention-frontoparietal ($\psi 5$), and limbic-temporal ($\psi 6$) patterns of functional connectivity. LEiDA identified 13 recurrent phase-locking states that showed consistent correspondence with canonical resting-state networks, including the default-mode, visual, dorsal attention, and frontoparietal networks, with correlation coefficients ranging from $r = 0.48$ to $0.83$. The figure shows violin plots illustrating the distributions of FCH and LEiDA metrics in the final analytical sample of 3,298 participants selected from the subset of subjects with successfully processed connectome data ($N = 6,624$) and complete data for all variables and covariates of interest.

#### 2.2 Linear model fitting and model comparison

##### 2.2.1 Out-of-sample model comparison using LOO-CV

| **POWER** | | | |
| --- | --- | --- | --- |
| **Pollutant** | **Exposure window** | **Model type** | **Weight** |
| $PM_{2.5}$ | Prenatal | Null | 0.050 |
| | | Pollutant-only | 0.395 |
| | | Fully adjusted with pollutant × ADI interaction | **0.555** |
| | Late-childhood | Null | 0.049 |
| | | Pollutant-only | 0.391 |
| | | Fully adjusted with pollutant × ADI interaction | **0.560** |
| $O_3$ | Prenatal | Null | 0.045 |
| | | Pollutant-only | 0.378 |
| | | Fully adjusted with pollutant × ADI interaction | **0.577** |
| | Late-childhood | Null | 0.044 |
| | | Pollutant-only | 0.392 |
| | | Fully adjusted with pollutant × ADI interaction | **0.564** |
| $NO_2$ | Prenatal | Null | 0.045 |
| | | Pollutant-only | 0.399 |
| | | Fully adjusted with pollutant × ADI interaction | **0.555** |
| | Late-childhood | Null | 0.034 |
| | | Pollutant-only | 0.435 |
| | | Fully adjusted with pollutant × ADI interaction | **0.531** |
| **ENERGY** | | | |
| **Pollutant** | **Exposure window** | **Model type** | **Weight** |
| $PM_{2.5}$ | Prenatal | Null | 0.036 |
| | | Pollutant-only | 0.423 |
| | | Fully adjusted with pollutant × ADI interaction | **0.541** |
| | Late-childhood | Null | 0.036 |

| | | | |
|---|---|---|---|
| | | Pollutant-only | 0.421 |
| | | Fully adjusted with pollutant × ADI interaction | **0.543** |
| $O_3$ | Prenatal | Null | 0.034 |
| | | Pollutant-only | 0.391 |
| | | Fully adjusted with pollutant × ADI interaction | **0.575** |
| | Late-childhood | Null | 0.032 |
| | | Pollutant-only | 0.400 |
| | | Fully adjusted with pollutant × ADI interaction | **0.568** |
| $NO_2$ | Prenatal | Null | 0.036 |
| | | Pollutant-only | 0.410 |
| | | Fully adjusted with pollutant × ADI interaction | **0.554** |
| | Late-childhood | Null | 0.026 |
| | | Pollutant-only | 0.447 |
| | | Fully adjusted with pollutant × ADI interaction | **0.526** |
| **FRACTIONAL OCCUPANCY** | | | |
| **Pollutant** | **Exposure window** | **Model type** | **Weight** |
| $PM_{2.5}$ | Prenatal | Null | 0.229 |
| | | Pollutant-only | 0.347 |
| | | Fully adjusted with pollutant × ADI interaction | **0.424** |
| | Late-childhood | Null | 0.223 |
| | | Pollutant-only | 0.332 |
| | | Fully adjusted with pollutant × ADI interaction | **0.445** |
| $O_3$ | Prenatal | Null | 0.221 |
| | | Pollutant-only | 0.354 |
| | | Fully adjusted with pollutant × ADI interaction | **0.425** |
| | Late-childhood | Null | 0.223 |
| | | Pollutant-only | 0.358 |

| | | | |
|---|---|---|---|
| | | Fully adjusted with pollutant × ADI interaction | **0.419** |
| $NO_2$ | Prenatal | Null | 0.221 |
| | | Pollutant-only | 0.368 |
| | | Fully adjusted with pollutant × ADI interaction | **0.411** |
| | Late-childhood | Null | 0.224 |
| | | Pollutant-only | 0.371 |
| | | Fully adjusted with pollutant × ADI interaction | **0.405** |
| **DWELL TIMES** | | | |
| **Pollutant** | **Exposure window** | **Model type** | **Weight** |
| $PM_{2.5}$ | Prenatal | Null | 0.262 |
| | | Pollutant-only | **0.510** |
| | | Fully adjusted with pollutant × ADI interaction | 0.228 |
| | Late-childhood | Null | 0.259 |
| | | Pollutant-only | **0.498** |
| | | Fully adjusted with pollutant × ADI interaction | 0.243 |
| $O_3$ | Prenatal | Null | 0.245 |
| | | Pollutant-only | **0.483** |
| | | Fully adjusted with pollutant × ADI interaction | 0.272 |
| | Late-childhood | Null | 0.277 |
| | | Pollutant-only | **0.464** |
| | | Fully adjusted with pollutant × ADI interaction | 0.259 |
| $NO_2$ | Prenatal | Null | 0.290 |
| | | Pollutant-only | **0.479** |
| | | Fully adjusted with pollutant × ADI interaction | 0.231 |
| | Late-childhood | Null | 0.262 |
| | | Pollutant-only | **0.509** |
| | | Fully adjusted with pollutant × ADI interaction | 0.229 |

**Table S2. Summary of out-of-sample model comparison results across all connectome metrics and exposure windows.** For each exposure-metric combination, three candidate models were compared: a null model, a pollutant-only model, and a fully adjusted model including an interaction term between ADI and pollutant exposure. Model performance was evaluated using LOO-CV, and Bayesian stacking weights were computed to quantify the relative out-of-sample predictive performance of each candidate model. For each comparison, the model with the highest stacking weight was selected for subsequent statistical inference.

##### 2.2.2 Statistical inference from the best-performing models

| **POWER** | | | | |
| --- | --- | --- | --- | --- |
| **PM2.5** | | | | |
| **Window** | **Outcome** | **Predictor** | **Estimate** | **95% CI** |
| Late-childhood exposure | FCH4 | PM2.5 x ADI Q3 | 0.11* | [0.04; 0.18] |
| **O3** | | | | |
| **Window** | **Outcome** | **Predictor** | **Estimate** | **95% CI** |
| Prenatal exposure | FCH2 | O3 x ADI Q2 | -0.02 | [-0.04; -0.00] |
| | FCH6 | O3 x ADI Q5 | 0.03* | [0.01; 0.06] |
| Late-childhood exposure | FCH1 | O3 x ADI Q4 | 0.02 | [0.00; 0.05] |
| **NO2** | | | | |
| **Window** | **Outcome** | **Predictor** | **Estimate** | **95% CI** |
| Prenatal exposure | FCH1 | NO2 x ADI Q3 | 0.01 | [0.00; 0.02] |
| | | NO2 x ADI Q4 | 0.01* | [0.00; 0.03] |
| | FCH6 | NO2 x ADI Q4 | -0.01 | [-0.02; -0.00] |

**Table S3. Conditional effects of prenatal and late childhood air pollution exposure on FCHs power, moderated by ADI.** Summary of all conditional effects of air pollutant exposure across ADI quintiles on the prediction of functional connectome harmonics power. Associations were considered reliable when the 95% credible interval did not include zero. ** Effects with $pd > 0.975$ after correction for multiple comparisons.*

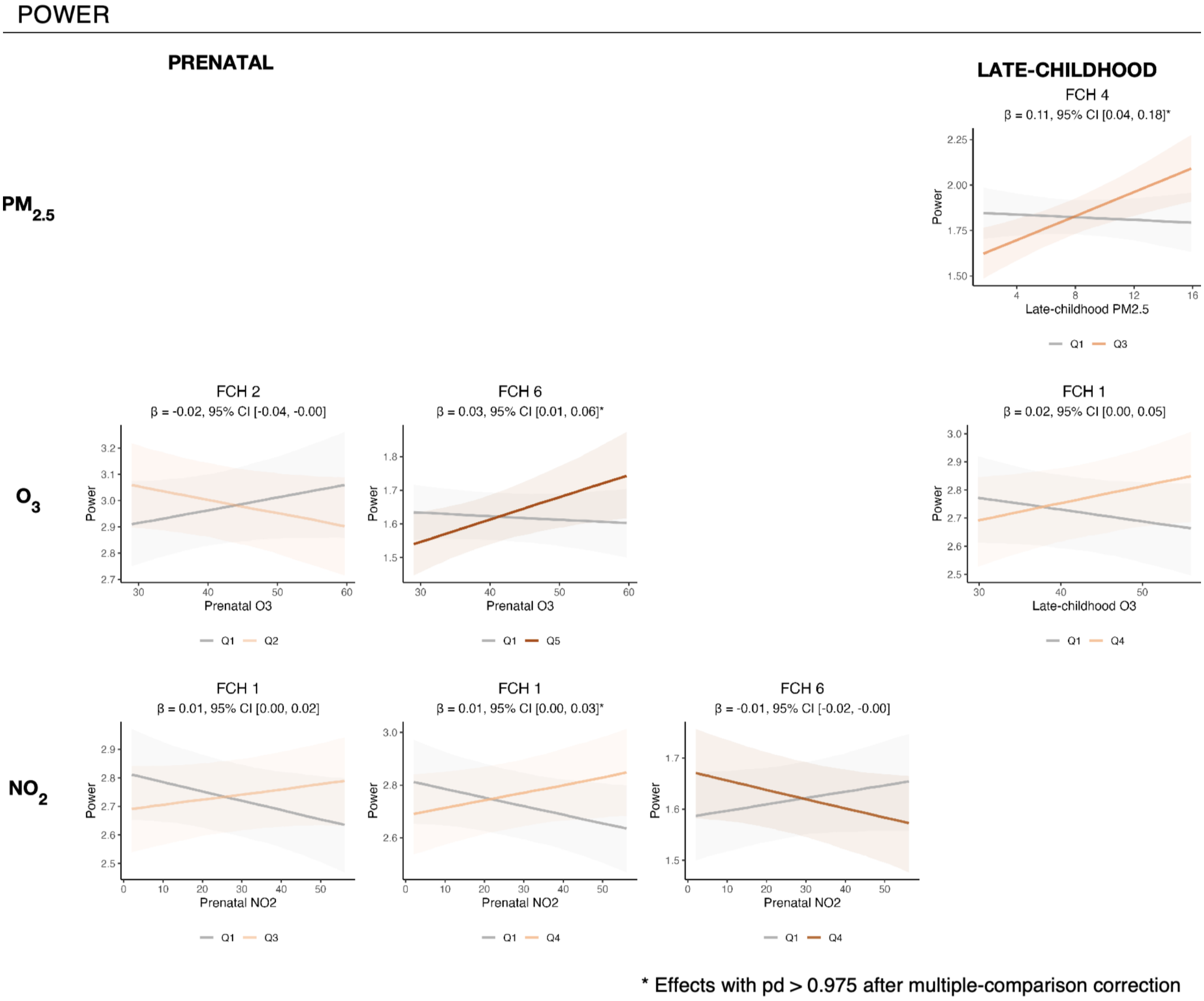


**Figure S6. Conditional effects of prenatal and late-childhood air pollution exposure on FCHs power, moderated by ADI (pd > 0.975 before correction).** ADI was categorized into quintiles based on the distribution of the continuous variable. Linear regression lines are color-coded according to the functional connectome harmonic associated with each effect: $\psi 1$, visual-sensorimotor harmonic; $\psi 2$, sensorimotor-multimodal harmonic; $\psi 3$, parieto-temporal harmonic; $\psi 4$, default-mode fronto-parietal harmonic; $\psi 5$, dorsal-attention fronto-parietal harmonic; $\psi 6$, limbic-temporal harmonic. Within each plot, the grey line represents the lowest ADI level (Q1), which served as the reference category against which all other quintiles were compared. Associations were considered reliable when the 95% credible interval (CI) did not include zero. ADI, Area Deprivation Index; PM2.5, particulate matter with aerodynamic diameter ≤2.5 μm; O3, ozone; NO2, nitrogen dioxide.

| **ENERGY** | | | | |
|---|---|---|---|---|
| **PM2.5** | | | | |
| **Window** | **Outcome** | **Predictor** | **Estimate** | **95% CI** |
| Late-childhood exposure | FCH4 | PM2.5 x ADI Q3 | 0.10* | [0.03; 0.17] |
| **O3** | | | | |
| **Window** | **Outcome** | **Predictor** | **Estimate** | **95% CI** |
| Prenatal exposure | FCH2 | O3 x ADI Q2 | -0.02 | [-0.04; -0.00] |
| | FCH6 | O3 x ADI Q5 | 0.03 | [0.00; 0.06] |
| Late-childhood exposure | FCH1 | O3 x ADI Q4 | 0.03* | [0.00; 0.05] |
| **NO2** | | | | |
| **Window** | **Outcome** | **Predictor** | **Estimate** | **95% CI** |
| Prenatal exposure | FCH1 | NO2 x ADI Q3 | 0.01 | [0.00; 0.02] |
| | | NO2 x ADI Q4 | 0.02* | [0.00; 0.03] |
| | FCH6 | NO2 x ADI Q4 | -0.01 | [-0.02; -0.00] |

**Table S4. Conditional effects of prenatal and late childhood air pollution exposure on FCHs energy, moderated by ADI.** Summary of all conditional effects of air pollutant exposure across ADI quintiles on the prediction of functional connectome harmonics energy. Associations were considered reliable when the 95% credible interval did not include zero. ** Effects with pd > 0.975 after correction for multiple comparisons*.

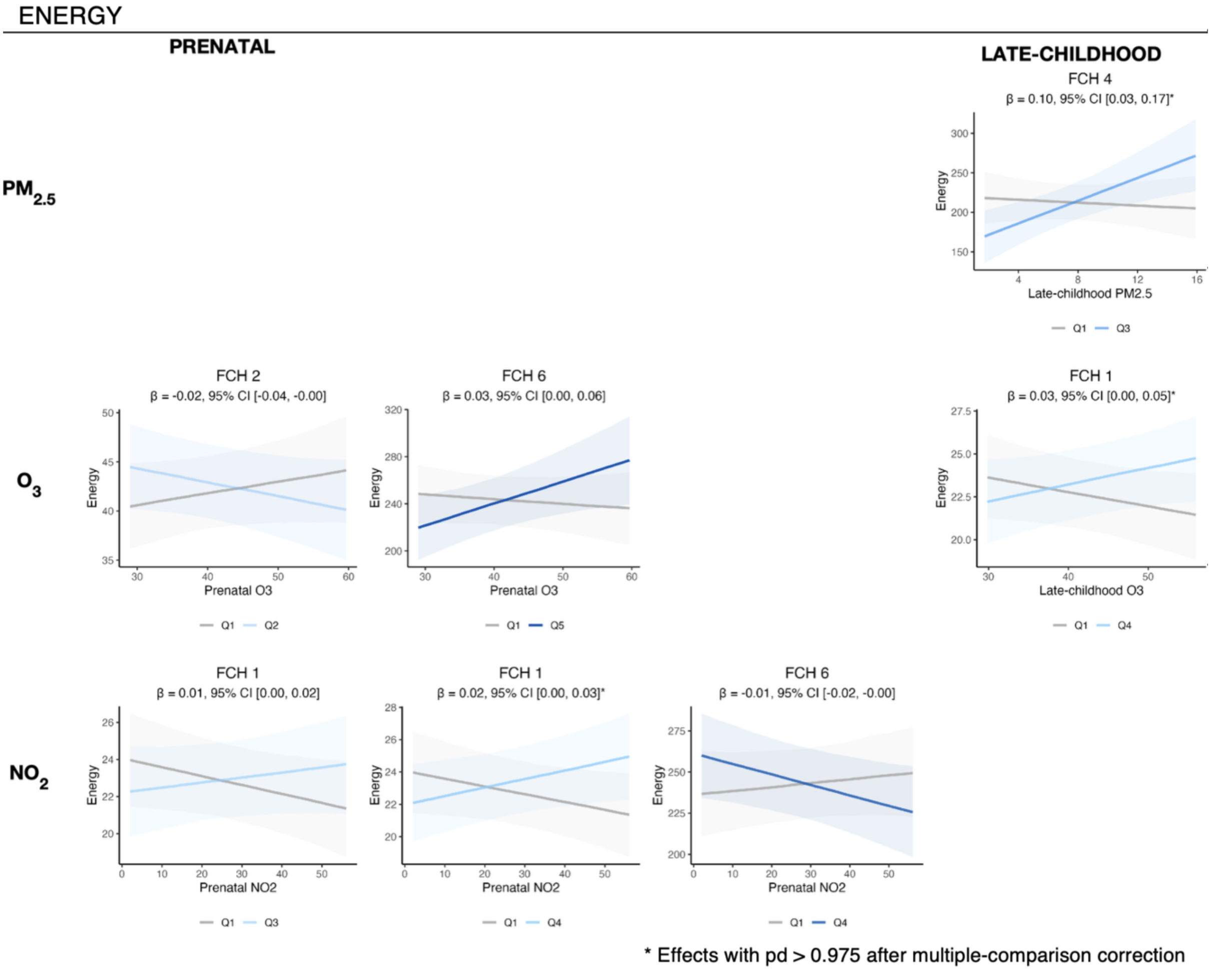

**Figure S7. Conditional effects of prenatal and late-childhood air pollution exposure on FCHs energy, moderated by ADI (pd > 0.975 before correction).** ADI was categorized into quintiles based on the distribution of the continuous variable. Linear regression lines are color-coded according to the functional connectome harmonic associated with each effect: $\psi 1$, visual-sensorimotor harmonic; $\psi 2$, sensorimotor-multimodal harmonic; $\psi 3$, parieto-temporal harmonic; $\psi 4$, default-mode fronto-parietal harmonic; $\psi 5$, dorsal-attention fronto-parietal harmonic; $\psi 6$, limbic-temporal harmonic. Within each plot, the grey line represents the lowest ADI level (Q1), which served as the reference category against which all other quintiles were compared. Associations were considered reliable when the 95% credible interval (CI) did not include zero. ADI, Area Deprivation Index; PM2.5, particulate matter with aerodynamic diameter ≤2.5 μm; O3, ozone; NO2, nitrogen dioxide.

| **FRACTIONAL OCCUPANCY** | | | | |
| --- | --- | --- | --- | --- |
| **PM2.5** | | | | |
| **Window** | **Outcome** | **Predictor** | **Estimate** | **95% CI** |
| Prenatal exposure | FO state 10 (VIS) | PM2.5 x ADI Q4 | -0.13* | [-0.24; -0.03] |
| | FO state 11 (FPN) | PM2.5 x ADI Q3 | 0.11 | [0.01; 0.22] |
| | FO state 2 (VIS) | PM2.5 | -0.07 | [-0.13; -0.00] |
| | FO state 7 (VIS) | PM2.5 | -0.07 | [-0.15; -0.00] |
| Late-childhood exposure | FO state 3 (VIS) | PM2.5 x ADI Q4 | -0.11 | [-0.21; -0.01] |
| | FO state 4 (DMN) | PM2.5 x ADI Q3 | 0.12* | [0.02; 0.21] |
| | FO state 5 (VIS) | PM2.5 x ADI Q3 | 0.15* | [0.05; 0.25] |
| | FO state 8 (DAN) | PM2.5 x ADI Q3 | 0.13* | [0.03; 0.23] |
| | | PM2.5 | -0.08 | [-0.15; -0.00] |
| | FO state 11 (FPN) | PM2.5 x ADI Q3 | 0.21* | [0.10; 0.31] |
| | | PM2.5 | -0.08 | [-0.15; -0.00] |
| **O3** | | | | |
| **Window** | **Outcome** | **Predictor** | **Estimate** | **95% CI** |
| Prenatal exposure | FO state 4 (DMN) | O3 x ADI Q4 | -0.16* | [-0.27; -0.05] |
| | | O3 | 0.08 | [0.00; 0.16] |
| | FO state 9 (DMN) | O3 x ADI Q4 | -0.12 | [-0.24; -0.01] |
| | FO state 11 (FPN) | O3 x ADI Q4 | -0.12 | [-0.23; -0.00] |
| Late-childhood exposure | FO state 2 (VIS) | O3 x ADI Q4 | 0.12 | [0.01; 0.23] |
| | FO state 4 (DMN) | O3 x ADI Q3 | -0.14* | [-0.25; -0.03] |
| | | O3 | 0.08 | [0.01; 0.16] |
| | FO state 5 (VIS) | O3 x ADI Q4 | 0.12 | [0.01; 0.23] |
| | FO state 11 (FPN) | O3 x ADI Q3 | -0.12 | [-0.24; -0.01] |
| **NO2** | | | | |
| **Window** | **Outcome** | **Predictor** | **Estimate** | **95% CI** |

| | | | | |
|---|---|---|---|---|
| Prenatal exposure | FO state 2 (VIS) | NO2 x ADI Q3 | 0.17* | [0.06; 0.27] |
| | | NO2 x ADI Q4 | 0.12 | [0.01; 0.23] |
| | | NO2 | -0.12* | [-0.19; -0.03] |
| | FO state 3 (VIS) | NO2 x ADI Q3 | 0.12 | [0.02; 0.23] |
| Late-childhood exposure | FO state 2 (VIS) | NO2 x ADI Q3 | 0.12 | [0.01; 0.23] |
| | FO state 13 (DAN) | NO2 | -0.11* | [-0.20; -0.02] |

**Table S5. Conditional and unmoderated effects of prenatal and late-childhood air pollution exposure on LEiDA phase-locking states fractional occupancy (pd > 0.975 before correction).** Summary of pollutant effects across ADI quintiles from models including ADI moderation, together with unmoderated pollutant-occupancy associations. Associations were considered reliable when the 95% credible interval did not include zero. * *Effects with pd > 0.975 after correction for multiple comparisons*.

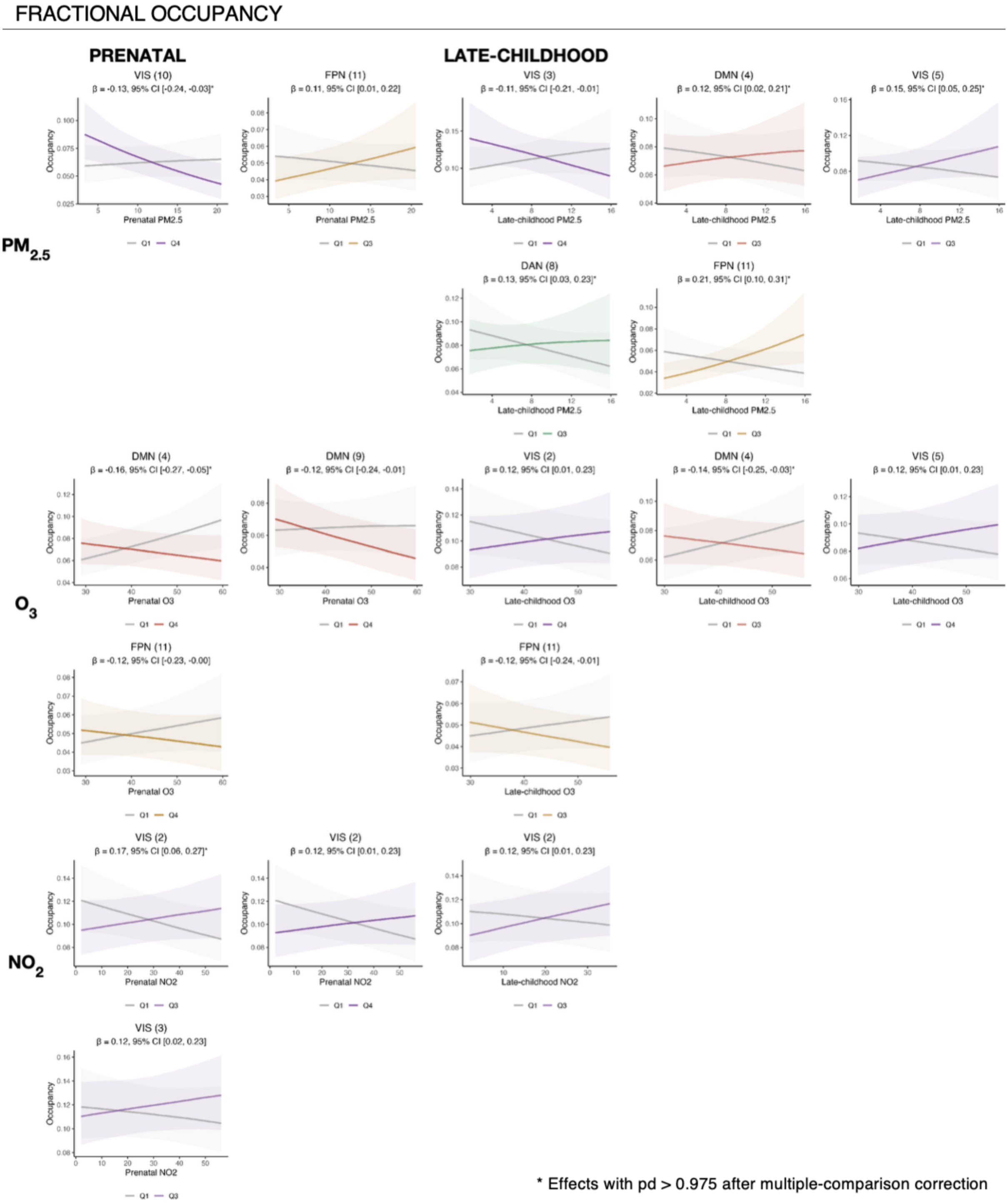


**Figure S8. Conditional effects of prenatal and late-childhood air pollution exposure on LEiDA phase-locking states fractional occupancy, moderated by ADI (pd > 0.975 before correction).** ADI was categorized into quintiles based on the distribution of the continuous variable. Linear regression lines are color-coded according to the resting-state network associated with each effect: red for default-mode network, violet for visual-network, green for dorsal-attention network, and yellow for frontoparietal network. Within each plot, the grey line represents the lowest ADI level (Q1), which served as the reference category against which all other quintiles were compared. Associations were considered reliable when the 95% credible interval (CI) did not include zero. ADI, Area Deprivation Index; PM2.5, particulate matter with aerodynamic diameter ≤2.5 μm; O3, ozone; NO2, nitrogen dioxide.

| **DWELL TIMES** | | | |
|---|---|---|---|
| PM2.5 | | | |
| **Window** | **Outcome** | **Estimate** | **95% CI** |
| Prenatal exposure | DT state 1 (DMN) | 0.02* | [0.01; 0.04] |
| | DT state 13 (DAN) | 0.02 | [0.00; 0.03] |
| Late-childhood exposure | DT state 6 (VIS) | -0.03* | [-0.06; -0.01] |
| O3 | | | |
| **Window** | **Outcome** | **Estimate** | **95% CI** |
| Prenatal exposure | DT state 9 (DMN) | -0.01* | [-0.02; -0.00] |
| | DT state 13 (DAN) | -0.01 | [-0.02; -0.00] |
| Late-childhood exposure | DT state 5 (VIS) | -0.01* | [-0.02; -0.00] |
| NO2 | | | |
| **Window** | **Outcome** | **Estimate** | **95% CI** |
| Late-childhood exposure | DT state 4 (DMN) | -0.01 | [-0.02; -0.00] |
| | DT state 9 (DMN) | -0.01* | [-0.02; -0.00] |

**Table S6. Conditional effects of prenatal and late-childhood air pollution exposure on LEiDA phase-locking states dwell times.** Summary of all conditional effects of air pollutant exposure on the prediction of phase-locking state dwell times. Associations were considered reliable when the 95% credible interval did not include zero. * *Effects with pd > 0.975 after correction for multiple comparisons*.

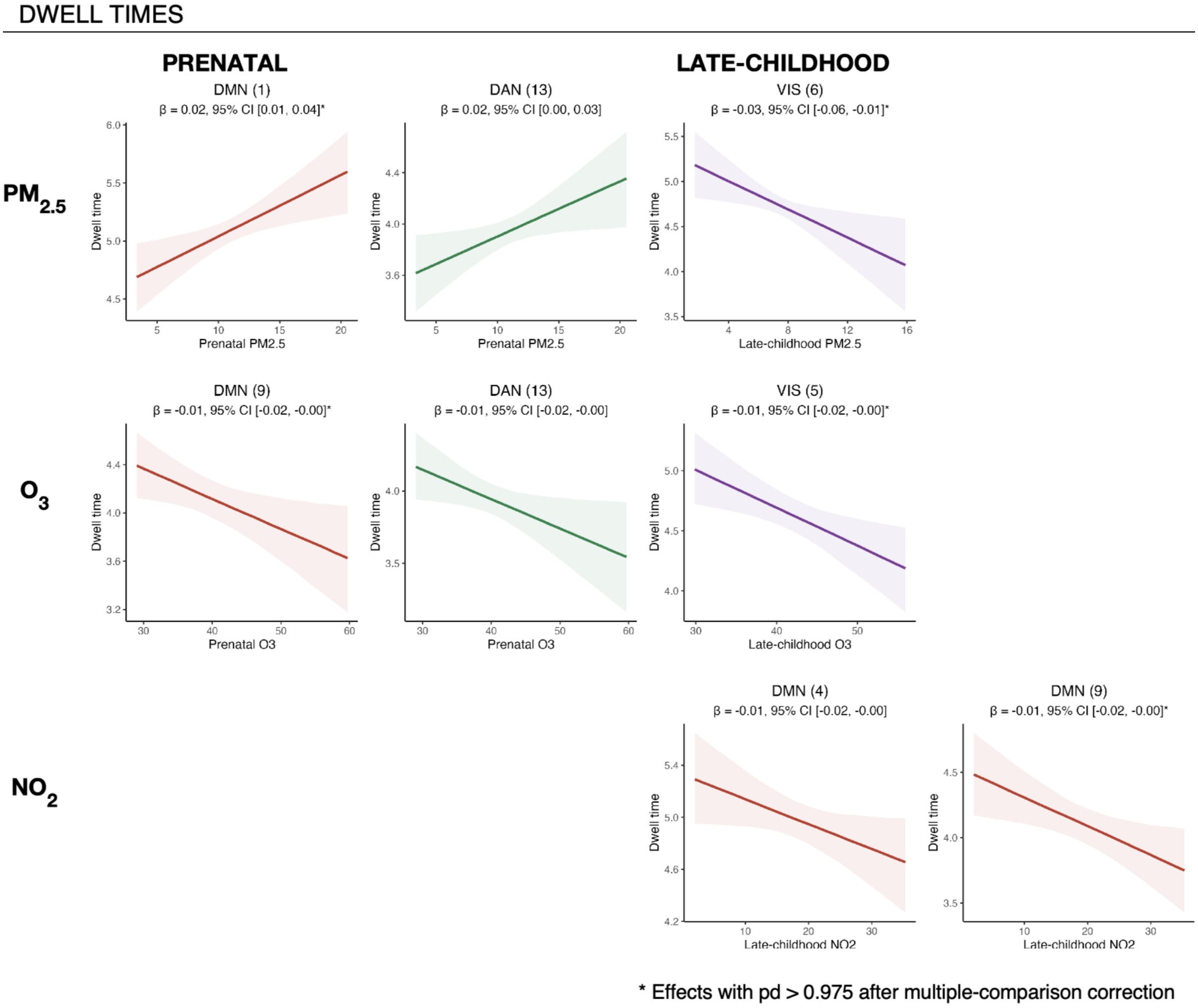



**Figure S9. Conditional effects of prenatal and late-childhood air pollution exposure on phase- locking state dwell times (pd > 0.975 before correction).** Linear regression lines are color-coded according to the resting-state network (RSN) associated with each effect: red for default-mode network, violet for visual network, and green for dorsal attention network. Associations were considered reliable when the 95% credible interval (CI) did not include zero. ADI, Area Deprivation Index; PM2.5, particulate matter with aerodynamic diameter ≤2.5 μm; O3, ozone; NO2, nitrogen dioxide.

#### 2.3 Mediation analysis

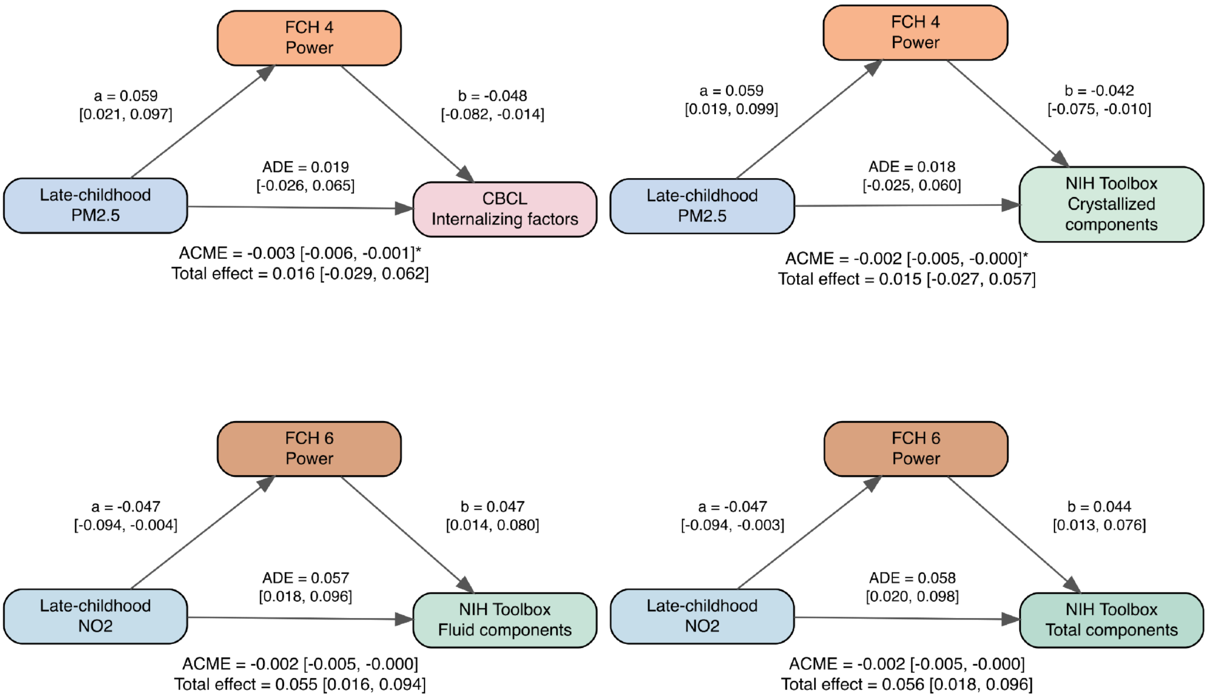


**Figure S10. Mediation analyses of the associations between prenatal and late-childhood air pollution exposure and neurocognitive and mental health outcomes using FCHs power as mediator (ACME, pd > 0.975).** Each metric was tested as a mediator of the association between pollutant exposure and behavioral outcomes, including NIH Toolbox Fluid, Crystallized, and Total Cognition age-corrected composite scores, and CBCL Internalizing and Externalizing scores. Mediation effects were estimated using Bayesian multilevel models, and path coefficients are denoted as a ($X \rightarrow M$), b ($M \rightarrow Y$), and the average direct effect (ADE; $X \rightarrow Y$). The indirect effect corresponds to ACME ($a \times b$), and the total effect is the sum of ADE and ACME. Only mediation models with a significant ACME (95% credible interval excluding zero) are displayed. ** Effects with pd > 0.975 after correction for multiple comparisons*.

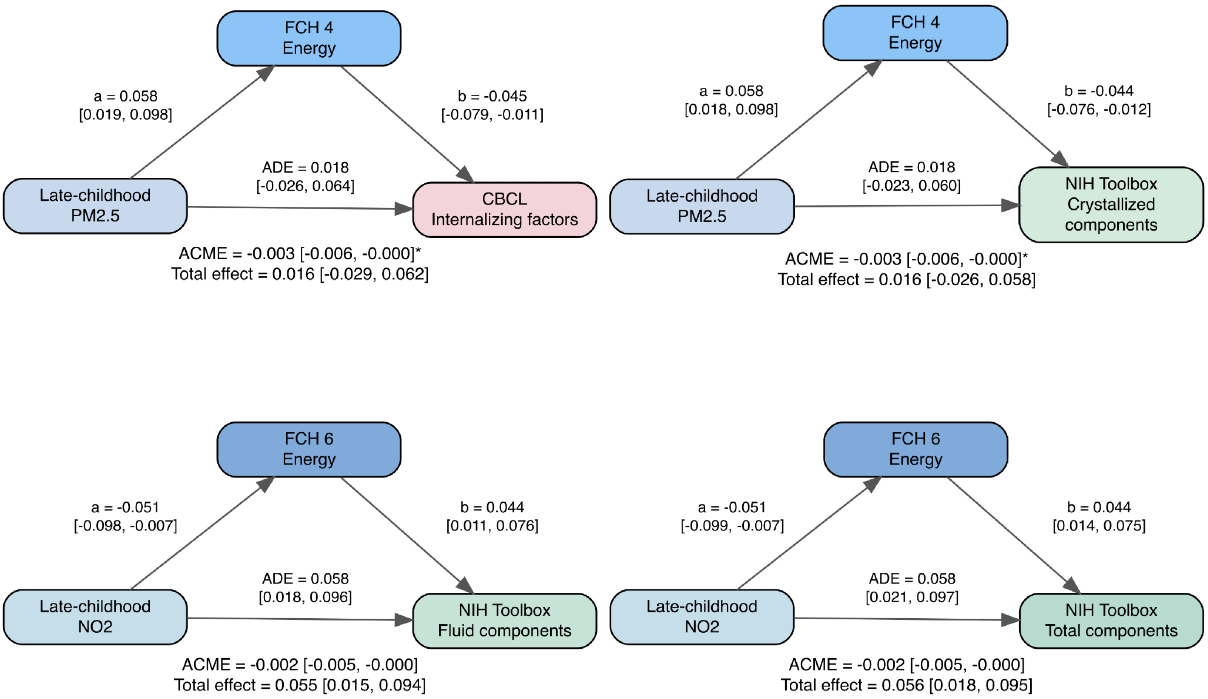

**Figure S11. Mediation analyses of the associations between prenatal and late-childhood air pollution exposure and neurocognitive and mental health outcomes using FCHs energy as mediator (ACME, pd > 0.975).** Each metric was tested as a mediator of the association between pollutant exposure and behavioral outcomes, including NIH Toolbox Fluid, Crystallized, and Total Cognition age-corrected composite scores, and CBCL Internalizing and Externalizing scores. Mediation effects were estimated using Bayesian multilevel models, and path coefficients are denoted as a ($X \rightarrow M$), b ($M \rightarrow Y$), and the average direct effect (ADE; $X \rightarrow Y$). The indirect effect corresponds to ACME ($a \times b$), and the total effect is the sum of ADE and ACME. Only mediation models with a significant ACME (95% credible interval excluding zero) are displayed. ** Effects with pd > 0.975 after correction for multiple comparisons*.

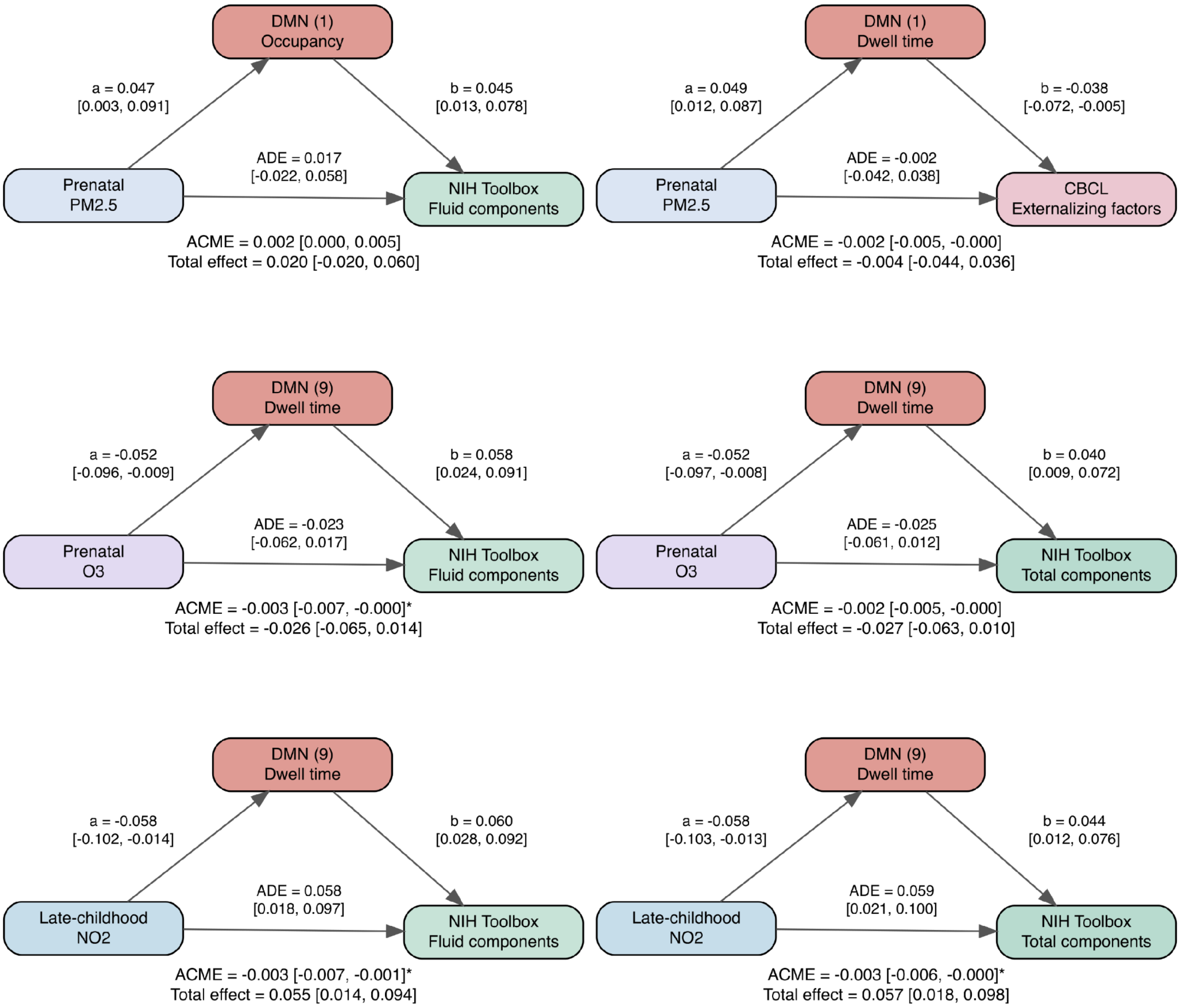


**Figure S12. Mediation analyses of the associations between prenatal and late-childhood air pollution exposure and neurocognitive and mental health outcomes using LEiDA fractional occupancy and dwell times as mediators (ACME, pd > 0.975).** Each metric was tested as a mediator of the association between pollutant exposure and behavioral outcomes, including NIH Toolbox Fluid, Crystallized, and Total Cognition age-corrected composite scores, and CBCL Internalizing and Externalizing scores. Mediation effects were estimated using Bayesian multilevel models, and path coefficients are denoted as a ($X \rightarrow M$), b ($M \rightarrow Y$), and the average direct effect (ADE; $X \rightarrow Y$). The indirect effect corresponds to ACME ($a \times b$), and the total effect is the sum of ADE and ACME. Only mediation models with a significant ACME (95% credible interval excluding zero) are displayed. ** Effects with pd > 0.975 after correction for multiple comparisons*.
